# Dehydrating and starving: *Endoconidiophora polonica* colonization leads to hydraulic and nutrient pool disruptions in Norway spruce

**DOI:** 10.64898/2026.11.27.769619

**Authors:** Julián D. Restrepo-Leal, Veit Grabe, Lukas Ernst, Hui Lyu, Michael Reichelt, Vincent Mattausch, Andrea Lehr, Jana Zitzmann, Jonathan Gershenzon, Maximilian Lehenberger

## Abstract

*Endoconidiophora polonica*, an *Ips typographus*-associated fungus, can kill Norway spruce (*Picea abies*), yet the mechanisms underlying host decline remain poorly understood. This study investigated how this phytopathogenic fungus impairs hydraulic conductivity and alters nutrient pool homeostasis. We inoculated spruce saplings with two *E. polonica* strains of varying virulence under well-watered or temporary drought-stressed conditions. We monitored stem water potential and phytohormones, quantified xylem embolism using X-ray micro-computed tomography, and measured hydraulic conductivity. Additionally, we analyzed saccharide and amino acid concentrations of the phloem and xylem sap of saplings, as well as the nutrient pools in the vascular tissues of ∼60-year-old spruce trees. Our results revealed that the highly virulent strain induced a significant decline in water potential and hydraulic conductivity, accompanied by increased abscisic acid levels. The hydraulic dysfunction was attributed to extensive xylem embolism. Furthermore, infection by both strains significantly reshaped nutrient pools in saplings and mature trees. No significant effects of the host’s hydration status on pathogen performance were found. We demonstrated that *E. polonica* progressively disrupts Norway spruce hydraulics via embolism spread and adversely impacts the reserves and translocation of nutrient pools. The simultaneous failure of water conductivity and nutrient homeostasis creates a systemic physiological collapse fatal to the host.

## 1. Introduction

Norway spruce is one of the most ecologically and economically important forest tree species in the temperate and boreal zones of Europe (Hlásny *et al*., 2021). However, the sustainability of Norway spruce stands is threatened by various insect pests (Lieutier *et al*., 2004). Among them, the European Spruce Bark Beetle, *Ips typographus*, is considered the most destructive insect attacking living trees in Europe (Wermelinger, 2004; Biedermann *et al*., 2019). Outbreaks of *I. typographus* can lead to the mortality of millions of trees and the situation is expected to worse as climate change—specifically high temperatures and extended droughts—may intensify the outbreaks (Hlásny *et al*., 2021; Washaya *et al*., 2024).

*Ips typographus* forms symbiotic associations with a wide range of bacteria, yeasts, and filamentous fungi (Baños-Quintana *et al*., 2024). Symbiotic phytopathogens are of particular interest, as they are believed to facilitate bark beetle colonization by weakening or directly killing the host plant (Paine *et al*., 1997). In fact, *I. typographus* transmits phytopathogenic fungi capable of colonizing living bark and sapwood, often resulting in a characteristic “blue stain” (which may also appear gray, brown, or black) (Krokene, 2015). These blue-stain fungi include *Endoconidiophora polonica*, *Grosmannia penicillata*, *Leptographium europhioides*, *Ophiostoma bicolor*, and *Ophiostoma piceae* (Krokene & Solheim, 1996). While most of these blue-stain fungi have been considered moderately or weakly virulent pathogens in conifers (Kirisits, 2004), certain *E. polonica* strains have been described as highly virulent, producing extensive phloem and xylem lesions and killing healthy Norway spruce trees following massive inoculation (Horntvedt *et al*., 1983; Christiansen, 1985a; Solheim, 1988; Krokene & Solheim, 1996, 1997, 1998).

Once *E. polonica* has been inoculated into the bark by *I. typographus*, it expands radially through the ray parenchyma and horizontally and longitudinally via sieve cells (phloem) and tracheids (xylem) (Franceschi *et al*., 1998). Within the xylem, *E. polonica* also grows laterally through pits (Franceschi *et al*., 1998). Expansion within the phloem triggers hypersensitive wound reaction zones, a host defense response characterized by localized cell death and the high accumulation of specialized metabolites, intended to contain the infection (Christiansen, 1985a; Netherer *et al*., 2021b). In the sapwood, the proliferation of *E. polonica* results in dysfunctional, desiccated xylem areas, referred to as ‘dry zones’ (Solheim, 1988; Krokene & Solheim, 1998; Kuroda, 2005). As the infection progresses, the needles discolor and eventually drop (Christiansen, 1985a). At this point of crown desiccation, it is evident that the tree has died.

It has been established that *E. polonica* infection, whether occurring alone (via artificial inoculations) or in association with *I. typographus* (during natural infestations), can adversely affect the host’s water relations. For example, Horntvedt et al. (1983) found a decrease in stomatal aperture, water potential, transpiration stream, and sapwood water content after *E. polonica* inoculation in Norway spruce trees aging from 31 to 140 years old. Kirisits & Offenthaler (2002) showed a dramatic decrease of sap flow density in ∼50-year-old trees after few weeks post-inoculation, and no measurable sap flow after 4–6 weeks. Similarly, Stříbrská *et al*. (2023) and Cosimo *et al*. (2026) observed a decline in the sap flow of Norway spruce trees attacked by *I. typographus*. Furthermore, using Norway spruce saplings as study model, Paljakka et al. (2020) found decreased sap xylem tension, stem hydraulic conductivity, and stem relative water content following inoculation. Despite these findings, the precise mechanisms by which *E. polonica* impairs the host’s water relations remain poorly understood.

Disruption of water flow can be caused by various factors, such as xylem obstruction by accumulation of pathogen biomass, host-derived materials—including plant defense responses—or the expansion of air bubbles within the xylem conduits (*i.e.,* embolism). The latter seems to be the most likely explanation in Norway spruce trees infected with *E. polonica* (Petit *et al*., 2026). For instance, the vertical extension of desiccated (dry zones) but unstained zones of sapwood following *E. polonica* inoculation strongly suggests a progressive expansion of air bubbles within the xylem conduits (Kirisits & Offenthaler, 2002; Kuroda, 2005). Air bubbles within xylem conduits disrupt the continuity of the water column, and the progressive spread of embolism leads to hydraulic failure, with fatal consequences for the tree (Tyree & Sperry, 1989; Preisler *et al*., 2021). Although the idea that embolism is induced or promoted by vascular pathogens has been known for decades (Zimmermann, 1983; Kirisits & Offenthaler, 2002; Kuroda, 2005), and a conceptual framework placing embolism as a key process leading to mortality in Norway spruce following *E. polonica/I. typographus* attacks exists (Paljakka *et al*., 2020; Petit *et al*., 2026), direct experimental validation is still scarce.

In addition, the colonization and collapse of the vascular tissue by *E. polonica* may also have a negative impact on the host’s nutrient translocation and reserves. For instance, a reduction of non-structural carbohydrates (NSC) in the phloem and sapwood of Norway spruce trees following *E. polonica* inoculation has been observed (Viiri *et al*., 2001; Lahr & Krokene, 2013). Beyond the decline of the carbohydrate pool, depletion of the nitrogen pool associated with *E. polonica* infection has not been established. Lahr & Krokene (2013) evaluated changes in nitrogen content in the phloem and sapwood following *E. polonica* inoculation or *I. typographus* attack, although they did not find any significant reduction. The depletion of carbohydrate and nitrogen pools can negatively impact the host’s physiology, as these reserves are essential for maintaining defense responses, cellular homeostasis, and osmoregulation (McDowell *et al*., 2008, 2022; Hildebrandt *et al*., 2015; Gessler *et al*., 2017; Heinemann & Hildebrandt, 2021; Kawade *et al*., 2023). Determining the extent to which *E. polonica* alters these nutrient pools is therefore paramount to understanding the systemic physiological collapse of Norway spruce.

Here, we aimed to provide insights into how *E. polonica* contributes to the mortality of Norway spruce, specifically focusing on the role of hydraulic dysfunction. To achieve this, we employed a multidisciplinary approach that included the examination of the temporal dynamics of key physiological parameters (stem water potential and phytohormones), the direct visualization and quantification of stem embolism via X-ray micro-computed tomography scanning (µCT), direct hydraulic measurements, and the determination of saccharide and amino acid pools in the phloem and xylem sap of 4-year-old potted Norway spruce saplings following inoculation with two *E. polonica* strains of varying virulence. Furthermore, the virulence of these strains and their impact on the nutrient pools in the vascular tissues of ∼60-year-old Norway spruce trees were evaluated. Given that drought events can trigger significant physiological changes in trees (Bréda *et al*., 2006; McDowell *et al*., 2008) and are considered key drivers of *I. typographus* outbreaks (Seidl *et al*., 2016; Marini *et al*., 2017; Netherer *et al*., 2021a; Hlásny *et al*., 2021; Washaya *et al*., 2024), we also assessed the effect of temporary drought stress—followed by the restoration of well-watered conditions—on the performance of *E. polonica* and the subsequent recovery capacity of the host.

## 2. Materials and Methods

### 2.1. Norway spruce saplings and growth conditions

Three-year-old saplings of Norway Spruce (*Picea abies*) were obtained from the nursery *Breitenworbis*, Germany) and transplanted in December 2024 into 2-L pots (17 cm diameter, 13 cm height) containing a 1:1 mixture of Klasmann-Deilmann Tonsubstrat (frost-conditioned black peat, 10–25 mm block-cut white peat, and 0–25 mm white peat) and Container Substrat 2 grob with 10% TerrAktiv® + 25% GreenFibre®. Saplings were maintained under field conditions at the Max Planck Institute for Chemical Ecology in Jena (50°54’25.1’’N, 11°34’10.5’’E, 150 m.a.s.l.). In April 2025, 7.5 g of Osmocote® Exact (14-8-11+2 MgO+TE) were added to each pot. In September 2025, 80 saplings were transferred to a growth chamber with controlled conditions. The chamber was set to 21 °C during the day (6:00–22:00) and 18 °C at night (22:00–6:00), with a 16-h photoperiod (6:00–22:00) at a light intensity of 250 µmol m^-2^ s^-1^, and a relative humidity of 65–72%. All the saplings were watered every two or three days. The saplings were acclimatized for at least 3 weeks before the experiment began.

### 2.2. Pathogenicity tests

#### 2.2.1. Fungal strains and virulence screening

Twenty fungal strains representing 11 species of *I. typographus*-associated fungi were used in this study. These strains are depicted in Table 1. Fungi were isolated and identified by Lehenberger *et al*. (2026), except for *Endoconidiophora polonica* CBS 138.38, *Ophiostoma ips* CBS 140090, and *Ophiostoma piceae* CBS 119251 that were obtained from The Westerdijk Fungal Biodiversity Institute (Utrecht, The Netherlands). In brief, fungi were isolated from the surface and heads of adult *I. typographus* beetles. Beetle surface and the removed head were transferred to sterile 1xPBS with 0.1% Tween 20, vortexed, and the resulting suspension was inoculated on Potato Dextrose Agar (PDA; Carl Roth, Germany). Fungal isolates were identified by sequencing the internal transcribed spacer (ITS) or the large subunit (LSU) rRNA. The primers for the ITS region were ITS-1 (TCCGTAGGTGAACCTGCGG) and ITS-4 (TCCTCCGCTTATTGATATGC). The primers for the LSU were LROR (GTACCCGCTGAACTTAAGC) and LR-5 (ATCCTGAGGGAAACTTC). ITS or LSU sequences were compared against the NCBI database using the BLASTn (Altschul *et al*., 1990). Identification of fungi were based on query cover and percentage identity of the best hit. All the isolates were maintained on PDA at 4 °C until use.

**Table 1.** Fungal strains and number of 4-year-old potted Norway Spruce trees showing wilting symptoms at 28 days post-inoculation. *n = 6* per strain.

| **Species<sup>a</sup>** | **Isolate** | **GenBank accession** | **Wilted plants** | **Dead plants** |
|---|---|---|---|---|
| ***Endoconidiophora polonica*** | **NG-471** | PQ897182 | 4 | 2 |
| *Endoconidiophora polonica* | NG-570 | PQ897209 | 4 | 2 |
| *Endoconidiophora coerulescens* | NG-633 | PQ900895 | 2 | 1 |
| *Endoconidiophora polonica* | NG-514 | PQ897196 | 1 | 1 |
| *Endoconidiophora polonica* | NG-435 | PQ897173 | 4 | 0 |
| *Endoconidiophora coerulescens* | NG-625 | PQ900887 | 3 | 0 |
| *Endoconidiophora polonica* | NG-582 | PQ897211 | 2 | 0 |
| *Endoconidiophora coerulescens* | NG-604 | PQ900865 | 2 | 0 |
| *Endoconidiophora coerulescens* | NG-628 | PQ900890 | 1 | 0 |
| ***Endoconidiophora polonica*** | **ML-331** | PX884903 | 0 | 0 |
| *Endoconidiophora polonica* | CBS 133.38 | Awaiting accession number | 0 | 0 |
| *Ceratocystiopsis minuta* | NG-473 | PQ900763 | 0 | 0 |
| *Grosmannia aurea* | ML-317 | Awaiting accession number | 0 | 0 |
| *Grosmannia europhioides* | ML-333 | Awaiting accession number | 0 | 0 |
| *Grosmannia penicillata* | NG-481 | PQ897185 | 0 | 0 |
| *Ophiostoma ainoae* | ML-336 | Awaiting accession number | 0 | 0 |
| *Ophiostoma bicolor* | NG-460 | PQ897178 | 0 | 0 |
| *Ophiostoma brunneolum* | NG-472 | PQ900762 | 0 | 0 |
| *Ophiostoma ips* | CBS 140090 | Awaiting accession number | 0 | 0 |
| *Ophiostoma picea* | CBS 119251 | Awaiting accession number | 0 | 0 |
| Mock inoculation |  |  | 0 | 0 |

<sup>a</sup>In bold, strains selected for further pathogenicity studies

To prepare the inoculum, twelve autoclaved Norway spruce phloem sticks (2.0–2.5 cm long and 0.3–0.5 cm wide) were placed in a Petri dish containing PDA and a cellophane layer. The phloem sticks were obtained from a felled mature tree from a spruce stand near Jena. A 4-mm agar plug containing mycelium was placed in the center of the Petri dish and incubated at 25 °C and 65 % relative humidity in darkness for 7 days until the sticks were colonized. Saplings were inoculated by creating vertical wounds with a sterile scalpel that reached the xylem. The wound dimensions corresponded to the length of the phloem sticks. Two inoculation sites were made per sapling: one between the second and third branches (lower inoculation site), and another between the third and fourth branches, on opposite sides of the stem (upper inoculation site) (Fig. 1a). Subsequently, a colonized phloem stick was inserted into each wound. Inoculation sites were sealed with Parafilm. Mock inoculations were performed using sterile phloem sticks incubated under the same conditions. Wilting symptoms were monitored for four weeks after inoculation. A plant was considered dead when all needles above the inoculation site discolored.

**Fig. 1.**
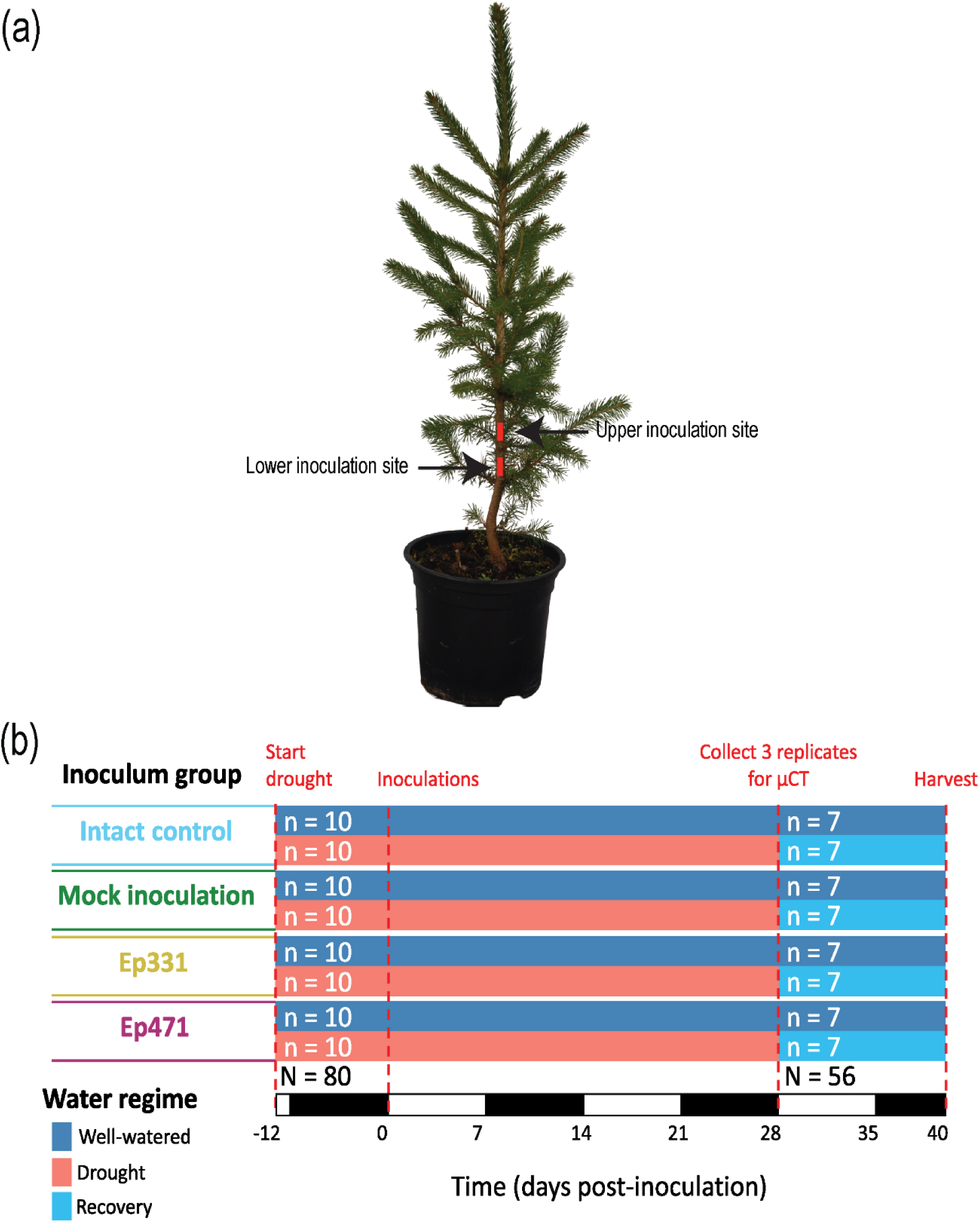
Inoculation sites (**a**) and experimental design (**b**) of 4-year-old potted Norway spruce trees inoculated with two strains of *E. polonica* (Ep471 and Ep331), mock inoculum, and intact plant control. Plants were subjected to two water regimes: well-watered or drought until 28 days post-inoculation (dpi), after which well-watered conditions were restored (Recovery phase). The drought condition started 12 days before inoculation. At 28 dpi, three replicates per treatment were collected for µCT scanning. The remaining plants were harvested at 40 dpi.

#### 2.2.2. Combining inoculation and temporary drought stress

Two strains of *Endoconidiophora polonica*, NG-471 and ML-331 (hereafter referred to as Ep471 and Ep331; Lehenberger *et al*., 2026), were selected for further pathogenicity studies based on their varying virulence. Ep471 exhibited high virulence, while Ep331 low virulence compared to other strains (Table 1 and Fig. S1). The selected strains were grown on Potato Dextrose Agar (PDA; Carl Roth, Germany) at 25 °C in darkness for 7 days before inoculum preparation.

Twenty saplings were used per inoculum group (*i.e.,* Ep471, Ep331, and Mock inoculation), and an additional twenty uninfected, unwounded plants were included as intact control. The saplings were watered using two regimes: (i) well-watered (60–100% pot capacity; 1,051–1,482 g pot weight) and (ii) drought stress (15–30% pot capacity; 567–729 g pot weight). Watering volumes were estimated gravimetrically. An initial weight was recorded after fully saturated pots had stopped dripping (*W_drained_* = *W_drained_pot_* - *W_pot_*). Subsequently, the substrate was completely dried in an oven at 80 °C for 48 h to determine the dry weight (*W_dry_*). *Pot Capacity* (the maximum amount of water the substrate can hold) was calculated as: *Pot Capacity (% w/w) = [(W_drained_ - W_dry_)/W_dry_]x100*. The reference pot weight was calculated as the combined mass of the pot, plant, and water at full *Pot Capacity*, based on four samples.

In total, ten saplings per inoculum group were subjected to drought stress (Fig. 1b). The remaining ten saplings per inoculum group were kept under well-watered conditions. The drought treatment started 12 days before inoculation by withholding irrigation. During the experiment, the weight of each pot was regularly monitored, and water was added when the weight approached the lower limit. The drought treatment was stopped 28 dpi by adding water to reach the pot weight of the well-watered plants (Supplementary Fig. S2).

### 2.3. Sampling

At 28 dpi, and before restoring irrigation in drought-treated plants, three replicates of each treatment were harvested to visualize embolism at the peak of drought stress, as described below. At 40 dpi, the remaining saplings were harvested (*n = 7* per treatment) in the following order: first, needles for stem water potential (Ψ_s_) measurements (*Section 2.5*) and phytohormone analysis (*Section 2.6*) were collected; second, the outer bark of the lower inoculation site was carefully removed to measure the length of necrotic phloem; third, the lower inoculation site was excised from the main stem, and its phloem and xylem were separated and placed in 2-mL tubes on ice until sap extraction (*Section 2.10*). Fourth, the upper stem part was immediately placed under distilled water and debarked, and the upper inoculation site was stored in 2-mL tubes at -80 °C for confocal laser scanning microscopy (CLSM; *Section 2.9*). While still submerged in water, a 4-cm debarked stem section from above the upper inoculation site was cut, placed in 50-mL tubes filled with distilled water, and kept on ice. Subsequently, the 4-cm debarked stem was sealed in paraffin wax and stored at -80 °C until used for X-ray micro-computed tomography scanning (µCT: *Section 2.7*) and hydraulic conductivity measurements (*Section 2.8*).

### 2.4. Stem water potential (Ψ_s_)

The stem water potential (Ψ_s_) is a key indicator of plant water stress, reflecting the tension of the sap within the xylem (Scholander *et al*., 1965). In water-stressed plants, Ψ_s_ decreases (becomes more negative). The Ψ_s_ of nontranspiring needles was measured for each sapling every three to four days between 11:00 and 13:00. Needles above both inoculation sites were sealed in a small bag covered with aluminum foil for at least 1 h to stop transpiration before measurement. At time of bagging, some needles were collected, immediately frozen in liquid nitrogen, and stored at -80 °C until used for phytohormone analysis and sap extraction. The twig containing the bagged needles was then cut and immediately placed in a Scholander pressure chamber (model 1505D; PMS Instruments, USA).

### 2.5. Phytohormone analysis

Frozen needles (100 mg fresh weight—FW) collected at 7, 14, 21, 28, 35, and 40 dpi were extracted and homogenized in 1.0 mL methanol containing 40 ng D4-salycilic acid (Santa Cruz Biotechnology, USA), 40 ng D6-jasmonic acid (HPC Standards GmbH, Germany), 8 ng D6-jasmonic acid-isoleucine (HPC Standards GmbH, Germany), and 40 ng D6-abscicic acid (Toronto Research Chemicals, Toronto, Canada). Samples were agitated on a horizontal shaker at room temperature for 30 min, followed by homogenization using a paintshaker (Skandex SO-10M, Fluid Management Europe, The Netherlands) and four 4-mm stainless steel beads (Askubal, ASK Kugellagerfabrik Artur Seyfert GmbH, D-70825 Korntal-Münchingen, Germany) for two 3-minute cycles. The homogenate was centrifuged at 13,000 rpm for 10 min at 4 °C, and the resulting supernatant was collected for analysis.

Phytohormone analysis was performed by LC-MS/MS as in Heyer *et al*., (2018) on an Agilent 1260 series HPLC system (Agilent Technologies) with the modification that a tandem mass spectrometer QTRAP 6500 (SCIEX, Darmstadt, Germany) was used. Chromatographic separation was achieved on a Zorbax Eclipse XDB-C18 column (50 x 4.6 mm, 1.8 µm, Agilent Technologies). Water containing 0.05% formic acid and acetonitrile were employed as mobile phases A and B, respectively. The elution profile was: 0–0.5 min, 10% B; 0.5–4.0 min, 10–90% B; 4.0–4.02 min, 90–100% B; 4.02–4.5 min, 100% B and 4.51–7.0, min 10% B. Flow rate was kept at 1.1 ml/min and column temperature was maintained at 25°C. The mass spectrometer was equipped with a Turbo spray ion source operated in negative ionization mode. The ion spray voltage was maintained at -4,500 eV. The turbo gas temperature was set at 650°C. Nebulizing gas was set at 60 psi, curtain gas at 40 psi, heating gas at 60 psi, and collision gas was set to “medium”. The mass spectrometer was operated in multiple reaction monitoring (MRM) mode, details of the instrument parameters and response factors for quantification can be found in Supplementary Table S1. Phytohormones were quantified relative to the signal of their corresponding internal standard. Since we observed that both, the D6-labeled JA and D6-labeled JA-Ile standards (HPC Standards GmbH, Cunnersdorf, Germany) contained 40 % of the corresponding D5-labeled compounds, the sum of the peak areas of D5- and D6-compound was used for quantification.

### 2.6. µCT scanning for embolism visualization

The wax-sealed, 4-cm long debarked stem segments from each sapling were removed from the -80 °C storage and thawed at room temperature in distilled water for 10 min prior to µCT scanning. The stem segments were then recoated with paraffin wax to seal any cracks caused by storage at -80 °C and to prevent desiccation during the scan. As preparation of the scan, the coated stems were fixed upright onto a sample holder using adhesive putty tesa TACK (Tesa, Norderstedt, Germany). The 360° scans were acquired with a SkyScan 1272 (Bruker, Billerica, MA, USA) running with a voltage of 50kV, a current of 180µA, 550ms exposure time, 4 times averaging and 0.4° rotation steps. Captured images display 4µm pixel resolution at a camera binning of 2x2 (1640 x 2452px) and were saved as 16-bit TIFF. Subsequently the scans were reconstructed in NRecon 2.2.0.6 (Bruker, Billerica, MA, USA) with semi-automated post-processing steps to correct for misalignment during the scan, ring-artifacts as well as beam-hardening and defect pixels. The reconstructed TIFF-stacks were analyzed for their conductive and non-conductive tissue in Dragonfly 2025.1 (Comet group, Wünnewil-Flamatt, Switzerland). Single images from the central region of the stem were cleaned from the visible wax layer around the stem. Conductive tissue was segmented via an upper Otsu thresholding and non-conductive, air-filled areas via a lower Otsu thresholding. Before the volume measurement, generally non-conductive structures like the pith, traumatic axial and radial resin ducts, as well as cracks in the stem, were manually segmented and subtracted from both previous segmentations. The percentage loss of water-conducting area (PLA) was assessed by comparing the area of air-filled conduits versus the water-filled conduits.

### 2.7. Stem xylem hydraulic conductivity (K_s)_

Following µCT scanning, stem hydraulic conductivity (K_s_) was measured using the pressure-flow method (Sperry *et al*., 1988). The K_s_ measures the volume flow rate through a section of xylem under a given pressure gradient (Sperry *et al*., 2003). Stem segments were submerged in distilled water, and the paraffin wax was completely removed. The stems were attached to PVC tubes connected to a reservoir filled with degassed milli-Q water containing 10 mM KCl. The reservoir was elevated to a height of 1 meter to generate a pressure of approximately 10 kPa. The flow rate was then determined by recording the mass of water that passed through the stem over 10 min. This measurement was repeated three times, and the average was used for K_s_ calculations. K_s_ was determined based on the cross-sectional area and length of the xylem, as follows:

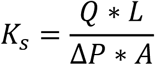

Where *Q* is the gravimetric flow rate, *L* the stem segment length, Δ*P* is the pressure drop across the segment, and *A* is the stem cross-sectional area.

### 2.8. Confocal laser scanning microscopy (CLSM)

Colonization of *E. polonica* strains in Norway spruce xylem was visualized using confocal laser scanning microscopy (CLSM). Frozen, debarked stems were manually sectioned with a microtome blade MX35 (Epredia, Kalamzoo, MI, USA) directly incubated with 100 µL of wheat germ agglutinin (WGA) tagged with Alexa Fluor 488 (Thermo Fisher Scientific, USA) at 10 µg mL^-1^ for 30 min in darkness, washed with phosphate-buffered saline (PBS) and mounted on 3d-printed object slides with glycerol. Transmitted light brightfield images were acquired with a Zeiss AXIO Zoom.V16 equipped with a PlanNeoFluar Z 1.0x objective (Zeiss, Oberkochen, Germany). Confocal micrographs were acquired on a LSM 880 equipped with an EC Plan-Neofluar 10x/0.3 objective without immersion (Zeiss, Oberkochen, Germany) as combined z-stacks of tile scans at a zoom setting of 0.6x and a resolution of 512x512 per tile (9µm pixel scaling). Alexa-Fluor 488 was excited with an Argon laser emitting at 488nm (8% transmission) via an MBS 488 and the detection window of the emission signal was adjusted to 490 – 534nm with a detector gain of 600, a pinhole of 0.93 AU and a pixel dwell time of 1.52µs without averaging. The line sequential detection of the autofluorescence channel of the wood used an excitation via a 405nm laser diode (6% transmission) via an MBS 405 with detection between 410 – 478nm, a detector gain of 600. The tile scans were stitched within the ZEN black software 2.1 SP3 (Zeiss, Oberkochen, Germany) and exported for contrast adjustment of the single channels in Photoshop (version 27.11, Adobe, San Jose, CA, USA).

### 2.9. Sap extraction from phloem, xylem, and needles

Sap from phloem, xylem, and needles collected at 40 dpi was extracted as previously described by Paljakka *et al*. (2017), using Corning™ Costar™ Spin-X™ centrifuge tubes containing a 0.22 µm cellulose acetate-based membrane (Fisher Scientific, Germany). Twenty needles stored at -80 °C were thawed at room temperature inside 2-mL tubes for 15 min prior to sap extraction. Freshly collected, ice-cooled phloem strips (1.5–2.0 cm^2^), xylem segments (1.5–2.0 cm long, 0.6–1.0 cm diameter), and the thawed needles were cut in half, and the cut surfaces were placed face-down against the membrane. Sap was extracted by centrifugation at 14,000 × g for 10 min at 4 °C. During the extraction process, the filter tubes were kept on ice. The resulting sap was collected, immediately frozen in liquid nitrogen, and stored at -80 °C until used for amino acid and sugar analyses.

### 2.10. Amino acid and saccharide analyses of phloem, xylem, and needle sap samples

The sap extracted from phloem, xylem, and needles was mixed with milli-Q water containing 10 µg mL^-1^ of a mixture of 15N/13C labeled amino acids (Isotec, Miamisburg, OH, USA), 5 µM of D5-tryptophane (Cambridge Isotope Laboratories, Inc.; Andover, MA), 5 µg/mL 13C6-glucose (Sigma-Aldrich), and 5 µg/mL 13C6-fructose (Toronto Research Chemicals, Toronto, Canada)

Amino acids were quantified with an LC-MS/MS using a C18-column (XDB-C18, 50 x 4.6 mm x 1.8 µm; Agilent, Santa Clara, CA, USA). For details on the chromatography and mass spectrometry (Agilent 1260 LC system (Agilent Technologies, Santa Clara, CA, USA) coupled with a QTRAP 6500 tandem mass spectrometer (AB Sciex, Darmstadt, Germany), see Crocoll *et al*. (2016) and Supplementary Table S2. The mass spectrometer was operated in positive ionization mode in multiple reaction monitoring mode. All amino acids were quantified relative to the peak area of the corresponding labeled compound, except for asparagine (using aspartate and a response factor of 1.0).

Sugars were analyzed as in Madsen *et al*. (2015), using an Agilent 1200 HPLC system equipped with an API5000 tandem mass spectrometer (AB Sciex, Darmstadt, Germany). The HPLC was equipped with a hydrophilic interaction liquid chromatography (HILIC) column (apHera-NH2 Polymer; Supelco, Bellefonte, PA, USA), and Chromatographic separation was performed using water and acetonitrile as mobile phases A and B, respectively with a flow rate of 1.0 mL min^-1^. The column temperature was maintained at 20°C. The mass spectrometer equipped with a turbo spray ion source was operated in the negative ionization mode. The ion spray voltage was maintained at −4,200 eV and the turbo gas temperature was set at 500°C. Nebulizing gas was set at 50 psi, curtain gas at 30 psi, heating gas at 50 psi, and collision gas at 3psi. Multiple reaction monitoring (MRM) was used to monitor analyte parent ion to product ion formation (Supplementary Table S3). Data were acquired using the software Analyst 1.5.1 and quantification was performed using the software MultiQuant 3.0.3 (Sciex, Massachusetts, USA). The concentrations of glucose and fructose were determined relative to the internal standards of 13C6-glucose and 13C6-fructose, respectively. The contents of sucrose, trehalose (both from Sigma-Aldrich), raffinose, and mannitol (Fluka) were calculated based on external standard curves. Sorbitol was quantified based on the external standard curve of mannitol, assuming a response factor of 1.0.

### 2.11. Evaluation of *E. polonica* pathogenicity in mature Norway spruce trees

In addition to the controlled experiments in saplings, we analyzed phloem and xylem samples collected from ∼60-year-old Norway spruce trees. This allowed us to evaluate the extent to which the impairment of plant stored resources by *E. polonica* infection observed in saplings is mirrored in adult trees under natural conditions. Forty adult trees were selected for pathogenicity studies between April 26 and June 28, 2025, where 16 were inoculated with Ep471, 8 with Ep331, and 16 were mock inoculations. The adult trees were located about 10 km East Jena (50°53’29.6’’N, 11°43’09.5’’E, 290 m.a.s.l.). Mean tree diameter at breast height was 27.0±5.2 cm. Based on the data from the Beutenberg meteorological station, located at the Max Planck Institute for Biogeochemistry in Jena (50°54’36.8’’N, 11°34’01.9’’E), 10.7 km from the sampling site, the mean daily temperature was 15.7 °C, the relative humidity was 66.7%, and the accumulate precipitation was 91 mm.

Inoculations were performed in a 40-cm wide band from about 1.2 to 1.6 m above ground along the whole tree circumference, with a density of approximately 330 inoculations/m^2^ (ranging from 90 to 150 inoculation points per tree). A bark plug was removed with a 1-cm cork borer, a PDA plug of same size containing either 7-day-old *E. polonica* mycelium or sterile agar was inserted into the wound and covered with the bark plug. Eight weeks post-inoculation, an outer bark strip (40 cm wide x 15 cm long) over 12–16 inoculation sites was removed and pictures were recorded to measure the phloem lesion size area for each tree. Subsequently, a 5-cm^2^ phloem strip surrounding an inoculation site was collected. With a 5-mm increment borer, a xylem piece of 5 cm long was collected from beneath the necrotic phloem. These samples were placed on dry ice during transport to the laboratory and stored at -20 °C.

Freeze-dried phloem and xylem samples (50 mg DW) were suspended in 100% methanol, homogenized using four 4-mm stainless steel beads for two 3-minute cycles, centrifuged, and the resulting supernatant was collected for amino acid and sugar analyses, as described above.

### 2.12. Statistical analyses

All the data analyses were performed in R version 4.5.1 (The R Core Team, 2025). To determine the effects of the inoculum group and the water regime on necrotic phloem size, PLA, K_s_, and amino acid and sugar levels, data were analyzed using Generalized Least Squares (GLS) models accounting for heterogeneous variances (“*nlme*” package; Pinheiro *et al*., 2026). The PLA, initially recorded as proportion (PLA_p_, where 0 < PLA_p_ < 1), was logit-transformed as ln (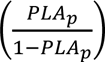) prior to analysis. Following the GLS models, post-hoc comparisons of the estimated marginal means (EMMs) were performed using Tukey’s HSD (“*emmeans*” package; Lenth *et al*., 2026). A P-value < 0.05 was considered significant. Nonlinear trends of Ψ_s_, ABA, and SA levels were assessed using Generalized Additive Mixed Models (GAMM), including inoculum group, water regime, and their interaction as fixed effects, with a smooth term for time (*k* = 13 for Ψ_s_ and *k* = 6 for ABA and SA) that varied by treatment (“*mgcv*” package; Wood, 2004). The models included individual plant as a random effect, condition-specific variance weights, and an ARMA(2,0) correlation structure for Ψ_s_ but not autocorrelation structure for ABA or SA. The absolute Ψ_s_, ABA and SA values were log*_e_*-transformed prior to model fitting to meet the assumptions of normality and homoscedasticity of residuals. JA and JA-Ile trends were assessed using a Generalized Linear Mixed-Effect Models (GLMM) to account for zero-inflation and positive continuous right-skewed data (“*glmmTMB*” package; McGillycuddy *et al*., 2025). The GLMM models included inoculum group, water regime, natural cubic spline-transformed time variable [ns(time, df = 2); “*splines*” package] and their interactions as fixed effects, and individual plant as a random effect. Zero-inflate probability with a logit link and dispersion were modeled as a function of the interaction between inoculum and water regime. Main effects and interaction terms in zero-inflate GLMMs were assessed using Wald chi-square (X^2^) tests (“*car*” package; Fox & Weisberg, 2019). Selection of models was based on the Akaike’s Information Criterion (AIC), and model assumptions were validated using visual inspection of residual diagnostic plots (Zuur *et al*., 2009). Principal Component Analysis (PCA) was performed on amino acid and saccharides concentrations to visualize the overall differences between treatments and identify the primary drivers of variation (“*factoextra*” package; Kassambara *et al*., 2026). Prior to PCA, data were Yeo-Johnson transformed, centered, and scaled (“*recipes*” package; Kuhn *et al*., 2026).

## 3. Results

### 3.1. Virulence of *E. polonica* strains

In the initial virulence screening, strains Ep471 and *E. polonica* NG-570 induced wilting symptoms in a higher proportion of saplings (four out of six) than the other strains. Additionally, these two strains, along with *Endoconidiophora coerulescens* NG-633 and *E. polonica* NG-514, caused the mortality of at least one spruce sapling at 28 dpi (Table 1; Fig. S1).

When combining fungal infections of a highly virulent strain (Ep471) and a low-virulence strain (Ep331) with different water regimes, Ep471 caused the mortality of four out of twenty spruce saplings—two well-watered and two drought-stressed plants—between 28 and 40 dpi, inducing needle discoloration and subsequently defoliation. No external symptoms were observed in saplings infected with Ep331 or mock inoculation. Size of necrotic phloem tissue varied according to the inoculum, although no significant differences were found between water regime groups (Fig. 2). In particular, strain Ep471 caused larger lesions than Ep331 and the mock inoculation control. This is in line with inoculations in mature trees, where the phloem lesion size was significantly larger following Ep471 inoculations (*p* < 0.0001). Ep471 also produced blue stain in the sapwood (Supplementary Fig. S3).

**Fig. 2.**
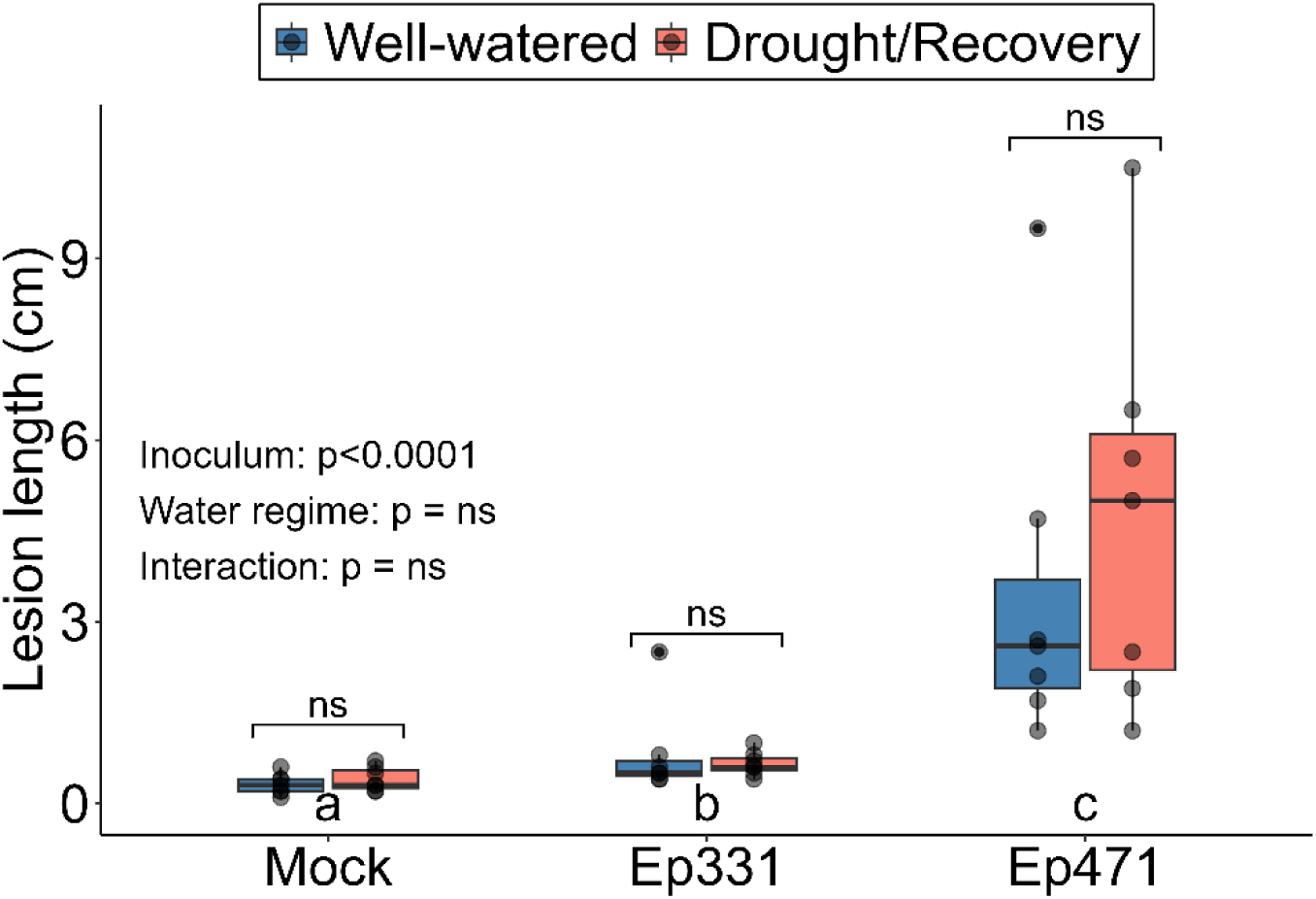
Lesion length (necrotic phloem tissue) in 4-year-old potted Norway Spruce trees inoculated with two strains of *E. polonica* (Ep471 and Ep331) and a mock inoculum (Mock) at 40 days post-inoculation (dpi). Plants were subjected to two water regimes: well-watered or drought until 28 dpi, after which well-watered conditions were restored (recovery phase). Different letters indicate significant differences between groups (*p* < 0.05) based on estimated marginal means with Tukey’s HSD adjustment following a GLS model accounting for heterogeneous variances among treatments. No significant interaction was detected; therefore, only the main effect of the inoculum was evaluated. Horizontal brackets indicate pairwise contrasts between both water regime groups (*p<0.05, ns: not significant). *n* = 7 per treatment.

### 3.2. Dynamics of stem water potential (Ψ_s_) and phytohormones

The temporal dynamics of Ψ_s_ were significantly influenced by the water regime and the inoculum source (*p* < 0.05; Fig. 3a). We observed three distinct response patterns: (i) a linear trend in well-watered plants inoculated with Ep331 or the mock inoculum, as well as in the intact controls (edf = 1.0; see Supplementary Table S4 for edf and F-statistics of each treatment); (ii) a non-linear trend in well-watered plants infected with Ep471, characterized by a progressive decline starting from 14 dpi (edf = 1.8, *F-statistic* = 45.9, *p* < 0.001); (iii) a pronounced, non-linear collapse in Ψ_s_ for all plants under drought stress, followed by recovery once well-watered conditions were restored at 28 dpi, although significant differences persisted between inoculum sources (Supplementary Fig. S4a). Specifically, among the drought-stressed plants inoculated with Ep471, three recovered to Ψ_s_ levels similar to those of the control plants (−0.62±0.16 MPa), one partially recovered but remained severely affected (−1.15 MPa), two continued to decline (<-2.85 MPa), and one individual had died by 28 dpi (<-6.0 MPa).

**Fig. 3.**
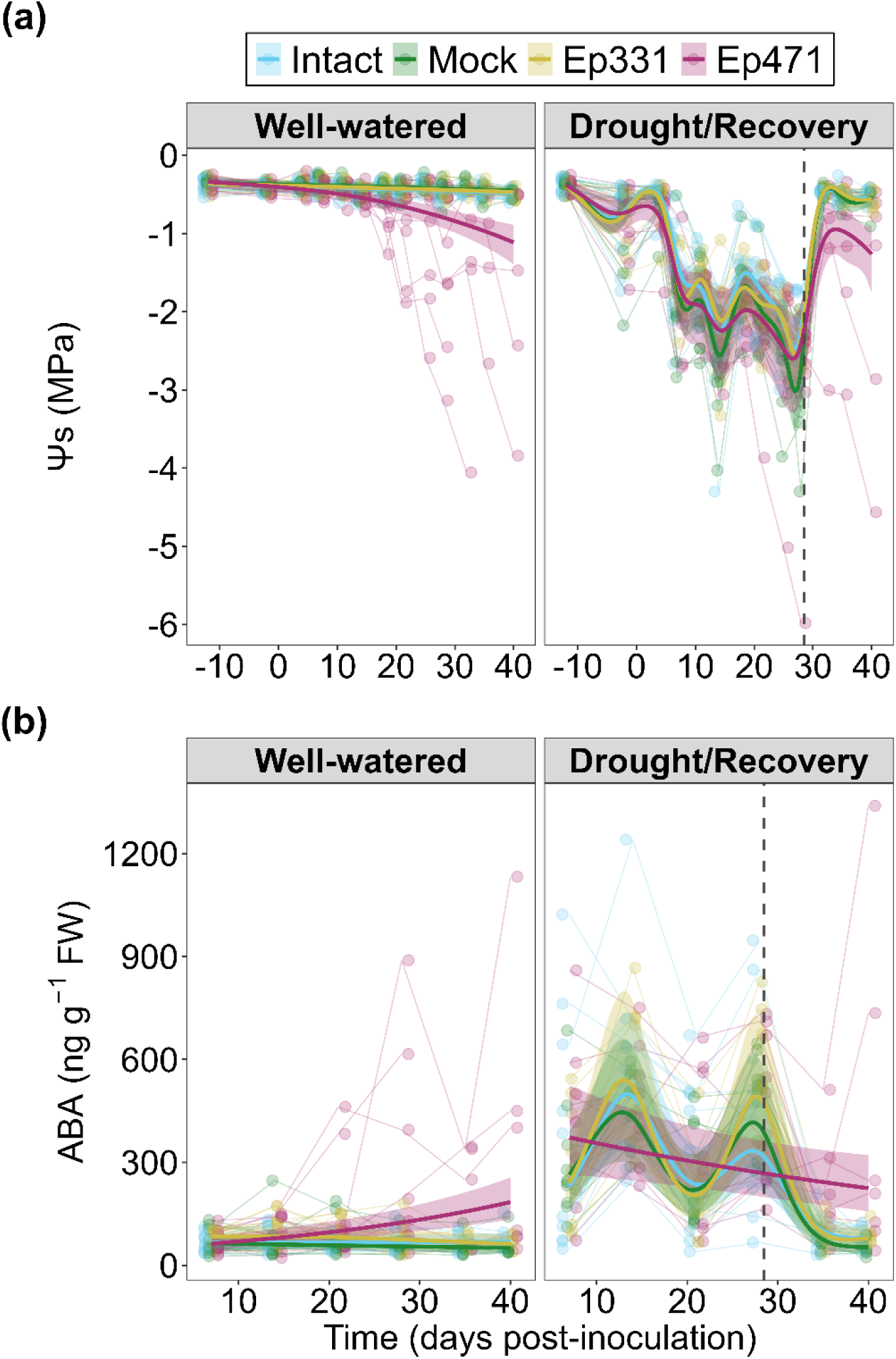
Dynamics of stem water potential (Ψ_s,_ **a**) and abscisic acid concentration (ABA, **b**) in 4-year-old potted Norway Spruce trees inoculated with two strains of *E. polonica* (Ep471 and Ep331), mock inoculum (Mock), and intact plant control (Intact). Plants were subjected to two water regimes: well-watered or drought until 28 days post-inoculation (vertical dashed line), after which well-watered conditions were restored (recovery phase). The drought condition started 12 days before inoculation. Raw data points are shown alongside smooth trend lines estimated from a GAMM with a random effect included for individual trees to account for repeated measures. Shaded areas indicate the 95% confidence intervals. *n* = 7 to 10 per treatment.

ABA levels were also influenced by the water regime and the inoculum source, with response patterns consistent with those observed for Ψ_s_: a linear trend in all well-watered plants but with significant change over time for Ep471-inoculated ones (edf = 1.0, *F*-statistics = 42.5, *p* < 0.001; Supplementary Table S4), and an increase in drought-stressed saplings followed by recovery at 28 dpi, with significant differences persisting in Ep471-inoculated plants compared to the other treatments (Fig. 3b, Supplementary Fig. S4b). SA levels exhibited nearly linear trends, with no significant differences between inoculum and water regime combination (*p* < 0.05; Supplementary Fig. S5a; Table S4). Zero-inflated GLMMs revealed significant three-way interactions for JA-Ile levels (X^2^ = 19.1, df = 6, *p* = 0.004) but no significant interactions for JA levels (Supplementary Table S5). In particular, certain plants infected with Ep471 showed substantially higher levels of JA and JA-Ile compared to the other treatments in both water regime, particularly at 28 dpi onward (Supplementary Fig. S5b,c).

Overall, these findings suggest a more severe impairment of water status in saplings infected with the high-virulence strain Ep471, regardless of whether the plants were subjected to drought stress.

### 3.3. Embolism and xylem stem hydraulic conductivity (K_s_)

Micro-CT images showed that the air-filled xylem stem area varied according to the inoculum source and water regime (Fig. 4a; Supplementary Fig. S6). Embolized tracheid areas appeared near the pith and were more pronounced in saplings infected with the high-virulence strain Ep471, followed by Ep331-infected, mock-inoculated, and intact control plants. For instance, analysis of the calculated percentage loss of water-conducting area (PLA) revealed that embolism was significantly influenced by the inoculum at 40 dpi, with Ep-471 infected plants showing a mean PLA of ∼50% in both water regimes (*p* < 0.05; Fig. 5a; Supplementary Table S6). In addition, a significant two-way interaction between inoculum and water regime was detected (*p* = 0.0475). In particular, intact control plants subjected to drought-recovered condition exhibited greater embolized areas than well-watered plants (∼27% vs. ∼9%). Mock-inoculated plants also exhibited higher PLA (∼18% and ∼26% for well-watered and drought-recovered conditions, respectively) than well-watered intact plants, although the differences were not significant (*p* > 0.05). These embolism patterns were also observed in saplings collected at 28 dpi (Supplementary Fig. S8).

**Fig. 4.**
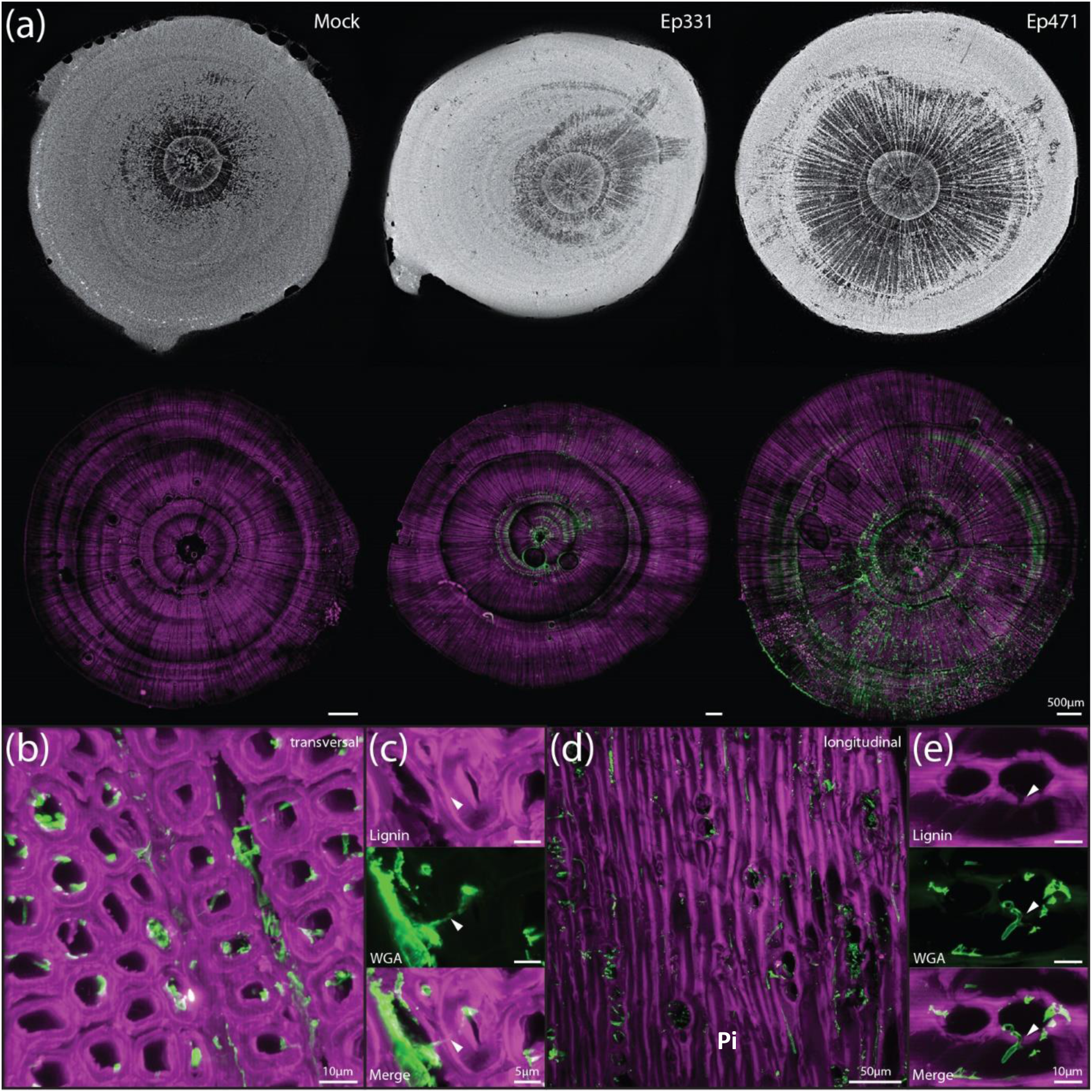
Representative X-ray micro-computed tomographic (µCT) and confocal laser scanning microscopy (CLSM) observations of debarked 4-year-old Norway spruce stems at 40 days post-inoculation (dpi). (**a**) Transverse µCT and CLSM images of the same stem xylem infected with *E. polonica* 471, *E. polonica* 331, and mock inoculum. (**b**, **c**) Transverse and (**d**, **e**) longitudinal CLSM images of the xylem filled with hyphae of *E. polonica* 471. In (**a**), embolized tracheids appear black, while water-filled tracheids appear light gray. In (**c**, **e**), channel markers are displayed (top: lignin autofluorescence; middle: WGA-Alexa Fluor 488; bottom: merge). Hyphae (arrow) can be seen passing from ray parenchyma (**c**) and resin ducts (**e**) to xylem lumen. Micro-CT images were performed on a section ∼1 cm above the inoculation site. CLSM images were taken on tissue immediately above to the inoculation site (≈1–2 mm). Fungal hyphae were stained with WGA-Alexa Fluor 488 (green).

**Fig. 5.**
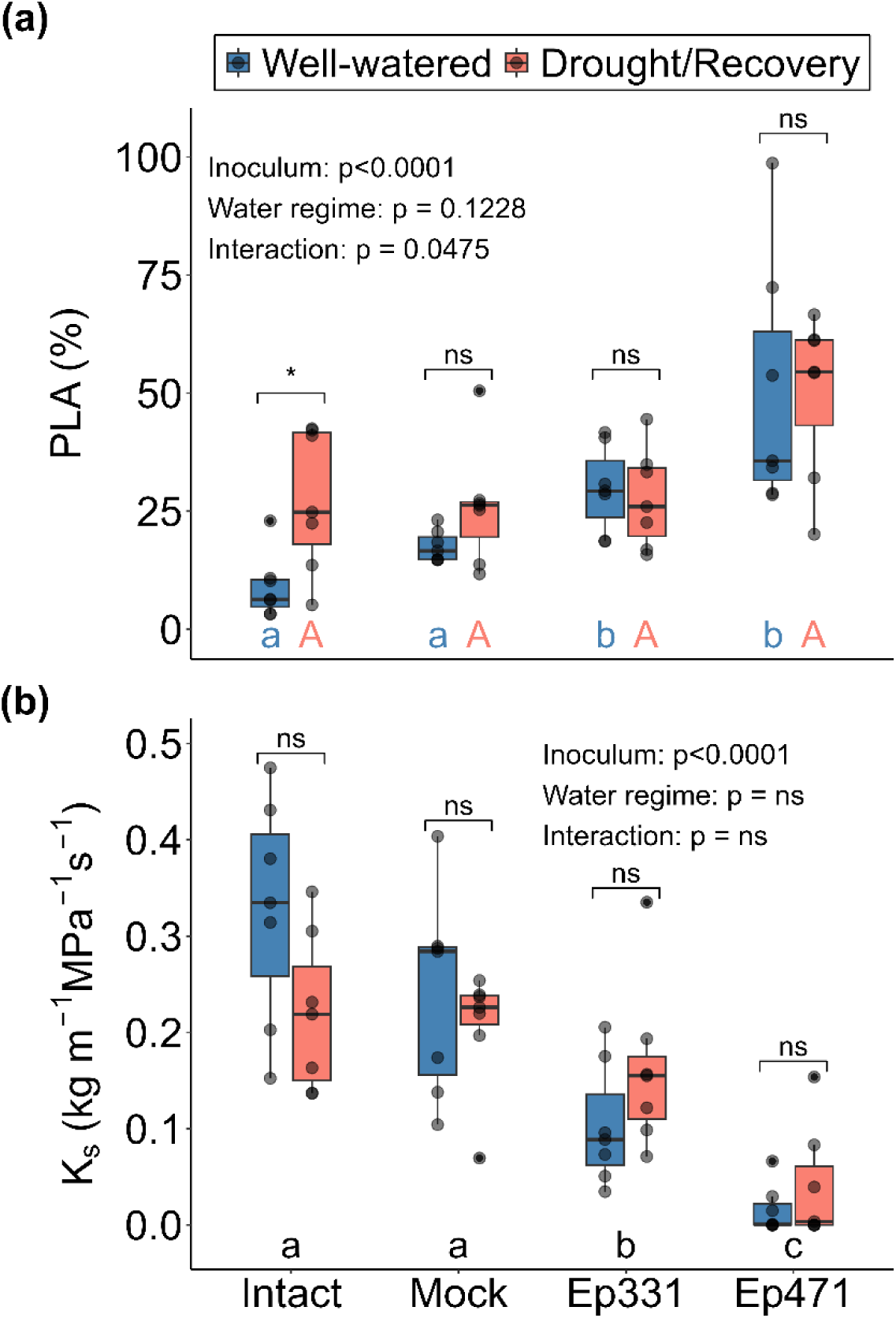
Percentage loss of water-conducting area (PLA, **a**) and stem xylem hydraulic conductivity (*K_s_*, **b**) in 4-year-old potted Norway Spruce trees inoculated with two strains of *E. polonica* (Ep471 and Ep331), mock inoculum (Mock), and intact plant control (Intact) at 40 days post-inoculation. Plants were subjected to two water regimes: well-watered or drought until 28 dpi, after which well-watered conditions were restored (recovery phase). Different letters indicate significant differences between treatments (*p* < 0.05) based on estimated marginal means with Tukey’s HSD adjustment following a GLS model accounting for heterogeneous variances among treatments. In (**a**), a significant interaction between inoculum group and water regime was found; therefore, differences were evaluated between groups within each water regime (indicated by uppercase and lowercase letters). In (**b**), no significant interaction was detected; therefore, only the main effect of the inoculum was evaluated. Horizontal brackets indicate pairwise contrasts between both water regime groups (*p<0.05, ns: not significant). *n* = 7 per treatment.

We further corroborated the correlation between PLA estimated from µCT images and the stem xylem hydraulic conductivity (K_s_) (Fig. 5b; Supplementary Fig. S9). Saplings infected with Ep471 exhibited the lowest K_s_, followed by Ep331-infected saplings. In contrast, the highest K_s_ was found in well-watered intact plants, followed by drought-recovered intact plants and mock inoculated controls. No significant influence was found for the water regime (*p* = 0.6758), and only a marginal effect was observed for two-way interaction (*p* = 0.0742). In particular, drought-stressed intact plants showed lower K_s_ (0.22±0.08 kg m^-1^ MPa^-1^ s^-1^) than well-watered ones (0.33±0.13 kg m^-1^ MPa^-1^ s^-1^).

CLSM observations depicted the pathway of *E. polonica* growth in the stem xylem, where more extensive xylem colonization seems to correlate with larger embolized tracheid area (Fig. 4). For instance, both Ep471 and Ep331 appeared to radially expand from the inoculation site towards inner areas of the xylem via ray parenchyma, which exhibited a particularly high fungal abundance. Hyphae then expanded among tracheids via bordered pits. In some cases, the xylem lumen was entirely occluded by hyphae, although many tracheids remain partially colonized or devoid of fungi (Fig. 4b).

### 3.4. Levels of saccharides and amino acids in xylem, phloem, and needle sap in Norway Spruce saplings

Principal Component Analysis (PCA) of the saccharide and amino acid concentrations in the sap extracted from phloem, xylem, and needles revealed a distinct separation according to inoculum group along PC3 (PC1 = 22.7%, PC2 = 17.1%, PC3 = 10.9% of total variance; Fig. 6a; Supplementary Fig. S10). Separation along PC3 was primarily driven by differential metabolite levels from both phloem and xylem sap, contributing 49.4% and 34.6% to PC3 variance, respectively (see Supplementary Table S7 for the contribution of each metabolite to PC1, PC2, and PC3). In contrast, needle sap samples showed metabolic stability across treatments, with a minimal contribution to PC3 variance (16.0%). This suggests that the inoculum effect on carbohydrate and nitrogen pools was predominantly localized in the stem vascular system.

**Fig. 6.**
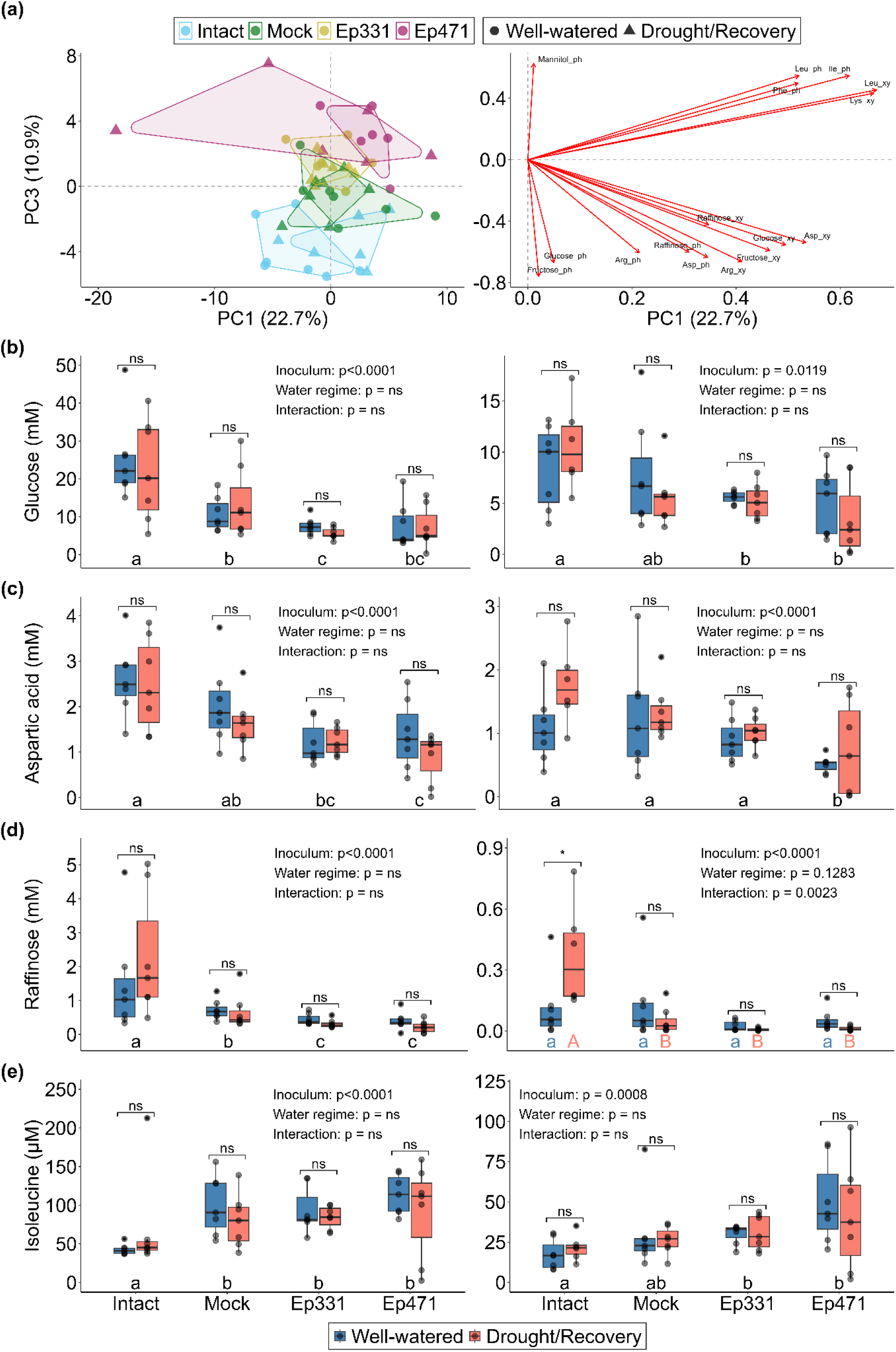
Multivariate ordination of saccharides and amino acids and concentration of key driver metabolites in sap samples of 4-year-old potted Norway Spruce trees inoculated with two strains of *E. polonica* (Ep471 and Ep331), mock inoculum (Mock), and intact plant control (Intact) at 40 days post-inoculation (dpi). (**a**) Score (left panel) and loading (right panel) plots of a Principal Component Analysis (PCA) depicting PC1 vs. PC3. (**b**) Glucose, (**c**) aspartic acid, (**d**) raffinose, and (**e**) isoleucine levels in phloem (left panel) and xylem (right panel) sap. Plants were subjected to two water regimes: well-watered or drought until 28 dpi, after which well-watered conditions were restored (recovery phase). In (**a**), hulls in score plots represent the boundaries of each treatment. Loading plot depicts metabolites contributing more than 2.0% for PC3. The abbreviations ph and xy in loading plot stand for phloem and xylem samples. Individual points represent biological replicates. In boxplots, different letters indicate significant differences between treatments (*p* < 0.05) based on estimated marginal means with Tukey’s HSD adjustment following a GLS model accounting for heterogeneous variances among treatments. In (**d**), a significant interaction between inoculum group and water regime was found; therefore, differences were evaluated between groups within each water regime (indicated by uppercase and lowercase letters). For the other metabolites, no significant interaction was detected; therefore, only the main effect of the inoculum was evaluated. Horizontal brackets indicate pairwise contrasts between both water regime groups (*p<0.05, ns: not significant). *n* = 6–7 per treatment.

The metabolites with the highest loadings on PC3 were fructose, glucose, Arg, Asp, mannitol, raffinose, Leu, Ile, Phe, and Lys from both phloem and xylem sap. Overall, Ep471-infected plants exhibited the lowest levels of hexoses, Arg, Asp, and raffinose, followed by Ep331-infected plants. In contrast, infected plants with either Ep471 or Ep331 showed higher levels of mannitol, Leu, Ile, Phe, and Lys compared to control plants (Fig. 6b-e; Supplementary Fig. S11).

The concentrations of the different metabolites were not significantly influenced by the water regime (*p* > 0.05) and only a significant two-way interaction was detected. For instance, raffinose level in xylem sap was particularly higher in drought-recovered intact plants than in well-watered control and the other treatments (Fig. 6d).

### 3.5. Levels of saccharides and amino acids in xylem and phloem tissue in Norway Spruce adult trees

PCA of saccharide and amino acid concentrations extracted from phloem and xylem tissue of ∼60-year-old trees revealed a distinct separation according to inoculum group along PC1 (PC1 = 35.0%, PC2 = 24.8% of total variance; Fig. 7a). Separation along PC1 was primarily driven by differential metabolite levels from phloem tissue, contributing 78.3% to PC1 variance (see Supplementary Table S8 for the contribution of each metabolite to PC1 and PC2). In the phloem, metabolites with the highest loadings on PC1 were Glu, Thr, Gln, sucrose, Asp, Val, Asn, Met, Ser, and mannitol. In the xylem, the highest loadings to PC1 were mannitol, Lys, sucrose, and raffinose. All these metabolites were lower in Ep471-infected trees, except for mannitol and Lys in the xylem, which were higher (Fig. 7b-e; Supplementary Fig. S11). Interestingly, concentrations of these metabolites in the xylem tissue of Ep331-infected trees were similar to those of Ep471-infected trees and significantly different from the mock inoculated controls, whereas in the phloem, metabolite levels in Ep331-infected trees were not significantly different from the mock inoculated controls.

**Fig. 7.**
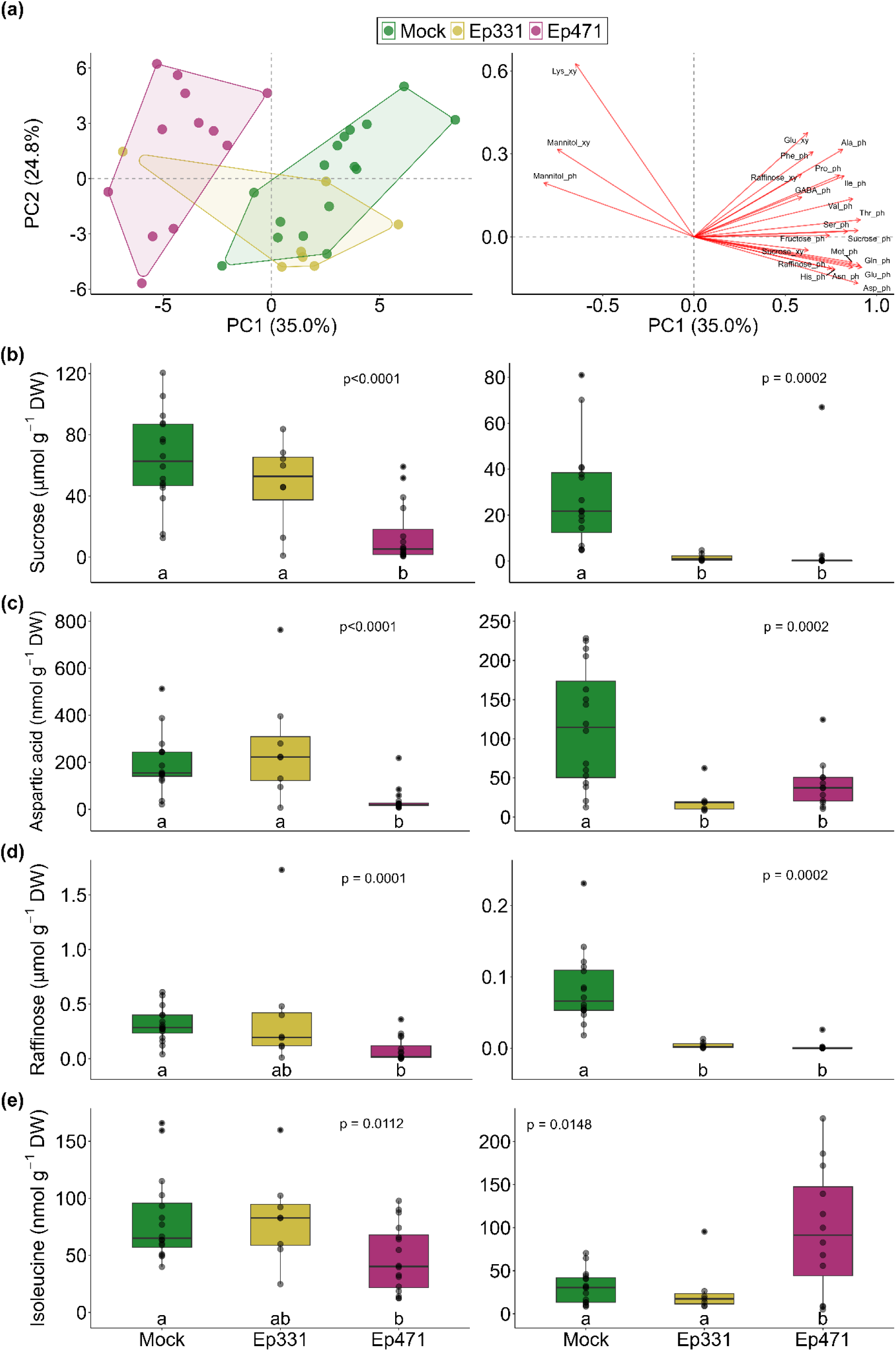
Multivariate ordination of saccharides and amino acids and concentration of key driver metabolites in the phloem and xylem of ∼60-year-old Norway Spruce trees inoculated with two strains of *E. polonica* (Ep471 and Ep331) and mock inoculum (Mock) at 8 weeks post-inoculation. (**a**) Score (left panel) and loading (right panel) plots of a Principal Component Analysis (PCA) depicting PC1 vs. PC2. (**b**) Sucrose, (**c**) aspartic acid, (**d**) raffinose, and (**e**) lysine levels in phloem (left panel) and xylem (right panel) tissue. In (**a**), hulls in score plots represent the boundaries of each treatment. Loading plot depicts metabolites contributing more than 2.0% for PC1. The abbreviations ph and xy in loading plot stand for phloem and xylem samples. Individual points represent biological replicates. In boxplots, different letters indicate significant differences between treatments (*p* < 0.05) based on estimated marginal means with Tukey’s HSD adjustment following a GLS model accounting for heterogeneous variances among treatments. *n* = 7–8 for Ep331-infected trees, 10–16 for Ep471- and mock-inoculated plants.

To determine whether the impairment of plant stored resources by *E. polonica* infection observed in saplings is mirrored in adult trees under natural conditions, we calculated the log_2_ *fold-change* in Ep331- and Ep471-infected plants relative to their respective mock inoculated controls for both saplings and adult trees. A significant positive Spearman’s rank correlation was found between the effect sizes of Ep471-infected saplings and Ep471-infected adult trees (ρ = 0.65, *p* < 0.0001), suggesting that Ep471 similarly affected the carbohydrate and nitrogen pools in the stem vascular system, regardless of tree age (Supplementary Fig. S12). For instance, metabolites significantly affected in saplings infected with Ep471—which included a reduction in hexoses, raffinose, and Asp levels and enrichment of mannitol, Leu, Ile, Phe, and Lys compared to controls—exhibited similar trends in adult trees (Fig. 6, Fig. 7; Supplementary Fig. S11). In contrast, no strong correlation was observed between Ep331-infected saplings and Ep331-infected adult trees.

## 4. Discussion

The phytopathogenicity of blue-stain fungi transmitted by the Eurasian spruce bark beetle *I. typographus—*most notably *E. polonica—*has been recognized for several decades (Horntvedt *et al*., 1983; Christiansen, 1985a; Solheim, 1988; Krokene & Solheim, 1996, 1998). However, the mechanisms underlying pathogenicity and virulence, as well as the physiological destabilization of the tree leading to decline and mortality, have not been fully determined (Petit *et al*., 2026; Cosimo *et al*., 2026). In this study, we observed that certain *E. polonica* strains, as well as *E. coerulescens* strains, caused wilting symptoms and the mortality of 4-year-old potted Norway spruce saplings. Further analysis provided evidence that the colonization of the Norway spruce stem by a highly virulent *E. polonica* strain leads to severe hydraulic impairments through extensive embolism and disrupts the pools of carbon and nitrogen. We found that the hydraulic failure induced by *E. polonica* infection was similar regardless whether plants were temporarily subjected to drought stress. In addition, we also observed similar disruptions to the carbon and nitrogen pools in mature trees infected with *E. polonica.* Interestingly, the low-virulence *E. polonica* strain, although it did not cause mortality, was also able to colonize the xylem, promote embolism, reduce stem hydraulic conductivity, and disrupt carbon and nitrogen pools, albeit with less severity.

### Temporary drought stress did not exacerbate *E. polonica* virulence

In this study, we found no significant differences in disease severity between well-watered 4-year-old Norway spruce trees and those subjected to drought stress following *E. polonica* infections. Both groups exhibited similar necrotic phloem extent, Ψ_s_, phytohormone levels, PLA, *K_s_*, and plant metabolite concentrations at the end of the experiment. Previous studies on the combined effects of fungal infections and drought stress in Norway spruce trees have shown contradictory results. For example, ∼5-m-tall trees deprived of precipitation over three consecutive growth seasons, with pre-dawn xylem Ψ of -1.0 MPa and down to -1.85 MPa, did not show differences in susceptibility towards *E. polonica* infections (Christiansen, 1992). Netherer *et al*. (2024) found that *E. polonica* caused a similar lesion area in drought-stressed (pre-dawn Ψ = -0.54 to -0.85 MPa) and control trees (pre-dawn Ψ = -0.35 to -0.62 MPa), although lesion size caused by *Grosmannia penicillata*, another *I. typographus*-associated fungus, was significantly larger in stressed trees. On the other hand, Christiansen & Glosli (1996) demonstrated that the effect of water regime on *E. polonica* infection was different in two Norway spruce clonal lines. In particular, disease severity in drought-stressed plants of the clone #582 (pre-dawn Ψ ca. -0.6 MPa) was similar to control trees (pre-dawn Ψ ca. -0.3 MPa), while disease severity in drought-stressed plants of the clone #194 (pre-dawn Ψ ca. -0.8 MPa) was significantly lower than control trees (pre-dawn Ψ ca. -0.4 MPa). In addition, Krokene *et al*. (2023) showed that certain *E. polonica* infections in 5-year-old trees were enhanced in severely drought-stressed plants (pre-dawn Ψ = -2.13 and -1.64 MPa at the moment of inoculation and after 13 weeks of drought, respectively) but not in mildly drought-stressed plants (pre-dawn Ψ = -0.87 and -1.21 MPa, respectively). Finally, Linnakoski *et al*. (2017) showed that disease severity caused by three different *E. polonica* strains was not generally affected by the water regime on 2-year-old seedlings, where the virulence of only one strain was significantly enhanced in drought-stressed plants (no Ψ was measured) while the other strains did not exhibit significant virulence differences relative to infections on well-watered plants.

Taken together, these findings suggest that the water regime—or more specifically the tree’s hydration status—may be a secondary, and in some cases negligible, factor influencing the *E. polonica* performance to colonize host tissues and induce systemic physiological collapse. Disease severity seems to be primarily driven by the pathogenic mechanisms of *E. polonica* strains and, secondarily, by the host’s individual response capacity to resist infection. Nevertheless, host responses can be greatly influenced by the plant water status, as severe drought stress is known to negatively affect the resin mobilization and synthesis of inducible chemical defenses, such as phenolics and terpenoids (Netherer *et al*., 2015, 2021a, 2024). Although a critical water status in the host does not appear to influence the performance of *E. polonica*, empirical evidence indicates that drought-stressed plants have lower resistance to *I. typographus* infestations (Netherer *et al*., 2015). Greater success in an *I. typographus* attack may lead to a higher density of *E. polonica* and other blue-stain fungi inocula. A larger quantity of inoculum may then be associated with more severe disease progression, as previous studies demonstrated with varied inoculation densities (Christiansen, 1985a,b). Therefore, water stress may be a major driver of *E. polonica* epidemics by indirectly facilitating its dissemination via *I. typographus*.

### *Endoconidiophora polonica* induced hydraulic disruption through extensive xylem embolism

Norway spruce saplings following *E. polonica* 471 infections exhibited a significant decline in Ψ_s_ together with increased abscisic acid levels (Fig. 3). Abscisic acid is known to accumulate in drought-stressed Norway spruce to promote stomatal closure, thereby maintaining Ψ_s_, in an attempt to avoid hydraulic failure (Moran *et al*., 2017; Ahmad *et al*., 2025). Both decreased Ψ_s_ and increased ABA indicate that *E. polonica* can induce severe hydraulic stress in the host. Hydraulic impairment in Norway spruce saplings following *E. polonica* infections was also reflected in a significant reduction in the xylem stem hydraulic conductivity (K_s_) (Fig. 5b). These results are in line with those of previous studies showing reduced K_s_ in saplings (Paljakka *et al*., 2020) or reduced sap flow in adult trees (Kirisits & Offenthaler, 2002) after *E. polonica* inoculations.

The decline in K_s_ appears to be a direct consequence of widespread xylem cavitation and the subsequent formation of embolism. Although we cannot rule out that direct xylem obstruction by hyphae may contribute to the reduction in hydraulic conductivity, hydraulic failure in this pathosystem is more plausibly attributed to embolism. Because embolized conduits are no longer available for water conduction, extensive embolism leads to tree death (Tyree & Sperry, 1989; McDowell *et al*., 2008; Preisler *et al*., 2021). In the present study, µCT imaging confirmed that sapwood colonization by *E. polonica* resulted in significantly increased embolism levels, which were strongly correlated with the decrease in K_s_ (Fig. 4; Fig. 5a). The extension of the embolism appears to be linked to the expansion of hyphae within the tracheids (Fig. 4a). As the infection advances, the hyphae provoke new cavitation events in newly colonized tracheids or, presumably more likely, facilitate the spread of embolism from an adjacent embolized conduit. For instance, it is known that *E. polonica* moves from one tracheid to another via bordered pits (Franceschi *et al*., 1998). Bordered pits work as safety valves that limit the spread of embolism; therefore, any compromise to the structural or functional integrity of these pit membranes could increase the host’s vulnerability to widespread embolism (Choat *et al*., 2008; Jansen *et al*., 2012).

It remains unclear how *E. polonica* affects the functionality of bordered pits. It is likely that this phytopathogen secretes plant cell wall-degrading enzymes (*e.g.,* cellulases, hemicellulases, and pectinases) to traverse pit membranes, as observed in other wilt pathogens, such as the fungus *Verticillium albo-atrum* (Cooper & Wood, 1980; Bishop & Cooper, 1983) and the bacterium *Xyllela fastidiosa* (Pérez-Donoso *et al*., 2010). *Endoconidiophora polonica* could also secrete specialized metabolites that affect the pit permeability. For example, Sperry & Tyree (1988) observed that the injection of oxalic acid—a well-known compound produced by various phytopathogenic fungi—in combination with calcium increased the embolism vulnerability of *Acer saccharum* stem segments. Structural damage to the pit membrane may increase porosity, which in turn affects the pressure at which cavitation occurs; specifically, larger pores lower the critical pressure threshold for embolism spread (Shen *et al*., 2002; Choat *et al*., 2008; Vincent, 2022). For instance, the structure of the pit membrane is central to the air-seeding hypothesis, which is considered the most common process of cavitation in plants (Zimmermann, 1983; Sperry & Tyree, 1988; Tyree & Sperry, 1989; Tyree & Zimmer, 2002; Shen *et al*., 2002; Choat *et al*., 2008). This mechanism involves the aspiration of a pre-existing air bubble passing through pit membrane pores due to an increase in the pressure difference (Tyree & Zimmer, 2002; Cochard, 2006; Vincent, 2022). If the pressure difference across the pit membrane pore surpasses a critical threshold, the air bubble is pulled into an adjacent water-filled conduit, potentially forming nanobubbles (Schenk *et al*., 2015). These nanobubbles can then coalesce, enlarge, become unstable and expand under decreasing liquid pressure, ultimately leading to embolism (Schenk *et al*., 2015).

The above explanation implies that *E. polonica* is not directly inducing cavitation, but rather acts as a propagation agent. For embolism to spread, some xylem conduits must already be embolized (Guan *et al*., 2021). Even under optimal growth conditions, plants could posse embolized conduits as result of vascular tissue growth that stretch and rupture the protoxylem, forming air-filled lacunae in mature tissues (Rockwell *et al*., 2014). This could explain why even intact, well-watered Norway spruce saplings exhibited some degree of embolism near the pith, a phenomenon also observed in other gymnosperm and angiosperm species (Brodersen *et al*., 2013; Choat *et al*., 2015, 2016; Torres-Ruiz *et al*., 2015, 2016; Rehschuh *et al*., 2020). It is noteworthy that the expansion of embolism following *E. polonica* infections (both Ep331 and Ep471) found in our study appears to originate in xylem sections near the pith and spread towards outer sections (Fig. 4; Supplementary Fig. S6, S7). This finding strongly suggests that the native embolized conduits in proximity to the pith serve as a source for the expanded embolism through the stem.

In addition, Norway spruce trees in nature are exposed to various factors that induce xylem embolism, including drought stress, freeze-thaw cycles during winter, and mechanical damage to stems (Zimmermann, 1983; Sperry & Tyree, 1988; Tyree & Sperry, 1989; Mayr *et al*., 2020). It is well established that drought induces embolism following a significant drop of water potential. Indeed, we observed this in intact control plants under drought conditions, which exhibited significantly higher embolism levels than well-watered intact plants, even 12 days after the restoration of well-watered conditions. This suggests that embolized xylem did not refill, or only partially refilled, as has been reported in other conifers (Utsumi *et al*., 2003; Brodribb *et al*., 2010; Choat *et al*., 2015; Rehschuh *et al*., 2020). Furthermore, mechanical damage to the bark triggers xylem embolism (Jupa & Pokorná, 2024). For instance, we observed that wounded well-watered plants (mock inoculated control) exhibited higher embolism levels than well-watered intact plants, pointing to wound-induced embolism (Fig. 5a). It can therefore be assumed that, under natural conditions, any successful bark penetration by *I. typographus* individuals can serve as a source of air entry, especially if their galleries penetrate into the outer surface of the sapwood. These wound-induced embolisms can then be spread into deeper xylem layers by the inoculated *E. polonica*.

Finally, *E. polonica* could directly induce cavitation. The mere presence of the pathogen within the tracheids may disturb the continuous water flow, creating micro-turbulences and localized pressure drops that, in a liquid under tension, could trigger cavitation. We also draw attention to the potential role of secreted fungal metabolites in the cavitation process and the subsequent spread of embolism. For example, *E. polonica* could modify the sap chemistry by producing surfactants—compounds capable of lowering the surface tension of the xylem sap. By lowering the surface tension, the critical pressure threshold for cavitation decreases (Schenk *et al*., 2015). Previous studies have demonstrated that the addition of surfactants increases xylem vulnerability to cavitation in both gymnosperm and angiosperm species (Sperry & Tyree, 1988; Choat *et al*., 2004; Cochard *et al*., 2009). Notably, Paljakka *et al*. (2020) reported a decrease in xylem sap surface tension following *E. polonica* infection, although no specific surfactant compounds were identified. Whether *E. polonica* secretes specialized metabolites and proteins that affect the surface tension of xylem sap or the structural integrity of bordered pits (*e.g.,* the aforementioned plant cell wall-degrading enzymes), ultimately driving cavitation events and embolism spread, remains to be elucidated.

### *Endoconidiophora polonica* infections disrupts carbohydrate and amino acid homeostasis in the sap and vascular tissues

In this study, *E. polonica* infections led to significant declines in non-structural carbohydrates (NSC; *e.g.,* glucose, fructose, raffinose) and certain amino acids, including aspartic acid and arginine, in both the phloem and xylem sap of 4-year-old potted Norway spruce saplings (Fig. 6; Supplementary Fig S11). These metabolites were also reduced in phloem and xylem tissue from ∼60-year-old trees infected with *E. polonica*, along with sucrose, glutamic acid, and glutamine (Fig. 7; Supplementary Fig S11). The reduction of NSC, including glucose, fructose, and sucrose, in Norway spruce trees following *E. polonica* inoculation has been previously reported (Viiri *et al*., 2001; Lahr & Krokene, 2013). To the best of our knowledge, the depletion of amino acids associated with *E. polonica* infection has not been reported. This depletion of NSC and amino acids may be explained by several non-exclusive processes. For example, *E. polonica* could directly consume these nutrients. Another possibility is that the disruption of vascular functionality—specifically phloem necrosis and xylem embolism—may impede translocation of carbon and nitrogen, or the host may be exhausting its nutrients reserves to support defense and repair mechanisms as infection progress (Oliva *et al*., 2014).

The depletion of carbon and nitrogen pools in the stem—such as glucose, fructose, sucrose, aspartic acid, glutamine, and asparagine—can lead to severe physiological destabilization of the tree. NSC shortage may lead to carbon starvation, with consequences such as the impairment of carbon-dependent metabolism required for survival, failure to maintain membrane stability, an inability to sustain defense responses, and the failure of osmoregulation essential for hydraulic maintenance (McDowell *et al*., 2008, 2022). On the other hand, amino acids—besides being the primary units of proteins—are precursors for diverse secondary metabolites, energy substrates, signaling molecules, and osmoprotectants (Hildebrandt *et al*., 2015; Heinemann & Hildebrandt, 2021; Kawade *et al*., 2023). In addition to compromising plant development, nitrogen shortage can trigger protein degradation, exacerbate carbon starvation, and impair osmoregulation due to the limited availability of nitrogen-containing osmoprotectants (Gessler *et al*., 2017).

It is noteworthy that during the spread of embolism, the dynamics of osmoprotectants may be critical in mitigating hydraulic failure. One proposed mechanism for embolism refilling involves the generation of osmotic gradients through the secretion of solutes—such as sugars, amino acids, and ions—which drive water from the surrounding intact xylem, phloem, and ray parenchyma into the embolized conduit (Brodersen *et al*., 2010; Mayr *et al*., 2014; Klein *et al*., 2018). In addition to sucrose and hexoses, raffinose is a recognized osmoprotectant that accumulates under water stress in various plant species, including Norway spruce (Deslauriers *et al*., 2014; Ivanov *et al*., 2019). Indeed, we observed a significant accumulation of raffinose in the xylem sap of drought-stressed intact plants, which persisted even 12 days after the restoration of well-watered conditions (Fig. 6d). Interestingly, raffinose levels were significantly reduced following *E. polonica* inoculation in both saplings and adult trees (Fig. 6d and Fig. 7d).

Regarding amino acids, proline is widely recognized for its role in osmotic adjustment in response to environmental stress (Ashraf & Foolad, 2007; Ditmarová *et al*., 2010). Although we observed higher mean levels of proline in the sap of drought-stressed intact plants, these differences were not statistically significant (*p* < 0.05), and proline levels remained unaffected by *E. polonica* infection. On the other hand, it is likely that other amino acids may serve as osmoprotectants in Norway spruce (Huang *et al*., 2021; Raza *et al*., 2026). For example, *Picea mariana* and *Picea glauca* exhibited increased levels of aspartic acid/Asparagine and glutamic acid/glutamine under drought conditions (Cyr *et al*., 1990). Indeed, amino acids such as aspartic acid, glutamic acid, glutamine, and arginine—typically reported as the most abundant amino acids in Norway spruce—are considered key for nitrogen storage and transport and may have a role as osmoprotectants (Schneider *et al*., 1996; Weber *et al*., 1998; Miflin & Habash, 2002; Geßler *et al*., 2003; Huang *et al*., 2021; Raza *et al*., 2026). The reduction of these osmoprotectants in infected Norway spruce, combined with the fungal invasion and damage to the phloem and ray parenchyma essential for lateral water movement, raises the possibility that *E. polonica* not only promotes embolism spread but also prevents the host from countering the induced water stress, thereby exacerbating hydraulic dysfunction and ultimately precipitating physiological collapse.

Conversely, *E. polonica*-infected plants exhibited increased levels of mannitol, leucine, and isoleucine in the sap of saplings and the vascular tissues of adult trees (Fig. 6, 7; Supplementary Fig S11, S12). Although some plants produce mannitol as an osmoprotectant, fungi are well-known to produce mannitol as a carbohydrate reserve and a protectant against osmotic and oxidative stress (Patel & Williamson, 2016). It is therefore likely that the quantified mannitol reflects the growth of *E. polonica* within the vascular tissues. On the other hand, the accumulation of branched-chain amino acids (BCAAs; *i.e.,* leucine, isoleucine, and valine) in plants is typically associated with protein degradation, although some authors question whether these amino acids play a protective role, given that they accumulate during water-stress conditions (Huang & Jander, 2017). Protein degradation in Norway spruce infected with *E. polonica* could be the result of nutrient recycling under starving conditions (autophagy) (Masclaux-Daubresse *et al*., 2017; Izumi & Ishida, 2019), the action of fungal proteases, or a combination of both. For instance, secreted proteases may be essential for fungal pathogenicity, as they contribute to nutrient acquisition and the inhibition of host defense responses, such as the breakdown of pathogenesis-related proteins (Chandrasekaran *et al*., 2016). Further investigations are needed to determine whether BCAAs can serve as osmoprotectants under drought conditions and whether *E. polonica* utilizes proteases during the infection process.

## Conclusion

In this study, we assessed how *E. polonica* contributes to the mortality of Norway spruce. From a virulence screening of 20 strains representing 11 fungal species associated with *I. typographus*, only two *E. polonica* strains and one *E. coerulescens* strain caused mortality in spruce saplings. Our results demonstrated that *E. polonica* promotes widespread xylem embolism, significantly impairing hydraulic conductivity. By comparing two strains of varying virulence, we found that the highly virulent strain colonizes extensive sections of the phloem and xylem, thereby increasing embolism levels. Furthermore, we observed that *E. polonica* infection disrupts the homeostasis of carbohydrate and nitrogen pools, which likely compromises the host’s osmoregulatory capacity and its ability to mitigate hydraulic stress. In addition, the pathogenic performance of *E. polonica* was not influenced by the host’s hydration status, suggesting that the fungus’s virulence is the primary driver of host decline. Taken together, the simultaneous failure to conduct water through the xylem, transport assimilates via the phloem, and maintain nutrient pools creates a systemic physiological collapse that is fatal to the host.

## Acknowledgements

We thank the Greenhouse Service team of the MPI-CE for their assistance in maintaining the Norway spruce saplings. We thank Daniel Veit and the Workshop team of the MPI-CE for providing the materials for the hydraulic conductivity measurements. We thank Tobias Engl for providing the WGA-Alexa Fluor 488. We are grateful to Jianbei Huang and Chanoh Park from the MPI-BGC for their technical support with the water potential measurements.

## Data availability

All data generated or analyzed during this study are included in this published article and its Supplementary Information.

## Author Contributions

JDRL, JG, and ML conceived and designed the research. JDRL, LE, HL, VG, MR, VM, AL, and JZ performed the experiments, collected and analyzed data. JDRL performed all statistical analyses and wrote the original draft manuscript. JG and ML acquired funding. All the authors reviewed the final draft of the manuscript.

