## Supplementary Information for "Dehydrating and starving: *Endoconidiophora polonica* colonization leads to hydraulic and nutrient pool disruptions in Norway spruce"

[+]Senior authorship: mlehenberger@ice.mpg.de

Maximilian Lehenberger. E-mail: mlehenberger@ice.mpg.de

Julián D. Restrepo-Leal: jleal@ice.mpg.de

**Table S1**. Details of analysis of phytohormones and plumbagin by LC-MS/MS [HPLC 1260 (Agilent Technologies)-QTRAP6500 (SCIEX)] in negative ionization mode.

| Q1 | Q3 | RT (min) | Compound | Internal std | RF | DP | CE |
| --- | --- | --- | --- | --- | --- | --- | --- |
| 136.93 | 93.00 | 3.3 | SA | D4-SA | 1.0 | -20 | -24 |
| 263.00 | 153.20 | 3.4 | ABA | D6-ABA | 1.0 | -20 | -22 |
| 209.07 | 59.00 | 3.6 | JA | D6-JA | 1.0 | -20 | -24 |
| 322.19 | 130.10 | 3.9 | JA-Ile | D6-JA-Ile | 1.0 | -50 | -30 |
| 140.93 | 97.00 | 3.3 | D4-SA | | | -20 | -24 |
| 269.00 | 159.20 | 3.4 | D6-ABA | | | -20 | -22 |
| 215.00 | 59.00 | 3.6 | D6-JA | | | -20 | -24 |
| 214.00 | 59.00 | 3.6 | D5-JA | | | -20 | -24 |
| 328.19 | 130.10 | 3.9 | D6-JA-Ile | | | -50 | -30 |
| 327.19 | 130.10 | 3.9 | D5-JA-Ile | | | -50 | -30 |

**Table S2** Details of analysis of amino acids by LC-MS/MS [HPLC 1260 (Agilent Technologies)-QTRAP6500 (AB SCIEX)] in positive ionization mode.

| Compound | Q1 | Q3 | RT (min) | Internal std | IS Q1 | IS Q3 | DP | CE |
| --- | --- | --- | --- | --- | --- | --- | --- | --- |
| Ala | 90.1 | 44.1 | 0.5 | U-13C,15N-Ala | 94.1 | 47.1 | 20 | 17 |
| Ser | 106.0 | 60.1 | 0.5 | U-13C,15N-Ser | 110.0 | 63.1 | 20 | 15 |
| Pro | 116.1 | 70 | 0.5 | U-13C,15N-Pro | 122.1 | 75.0 | 20 | 19 |
| Val | 118.1 | 72.2 | 0.5 | U-13C,15N-Val | 124.1 | 77.2 | 20 | 13 |
| Thr | 120.1 | 74.2 | 0.5 | U-13C,15N-Thr | 125.1 | 78.2 | 20 | 13 |
| Ile | 132.2 | 86.1 | 1.1 | U-13C,15N-Ile | 139.2 | 92.1 | 20 | 13 |
| Leu | 132.2 | 86.1 | 1.3 | U-13C,15N-Leu | 139.2 | 92.1 | 20 | 13 |
| Asp | 134.1 | 74.1 | 0.5 | U-13C,15N-Asp | 139.1 | 77.1 | 20 | 19 |
| Glu | 148.1 | 102.1 | 0.5 | U-13C,15N-Glu | 154.1 | 107.1 | 20 | 15 |
| Met | 150.2 | 104.1 | 0.7 | U-13C,15N-Met | 156.2 | 109.1 | 20 | 13 |
| His | 156.2 | 110.1 | 0.4 | U-13C,15N-His | 165.2 | 118.1 | 20 | 17 |
| Phe | 166.2 | 120.2 | 2.6 | U-13C,15N-Phe | 176.2 | 129.2 | 20 | 17 |
| Arg | 175.1 | 70.1 | 0.4 | U-13C,15N-Arg | 185.1 | 75.1 | 20 | 31 |
| Tyr | 182.1 | 136.2 | 1.4 | U-13C,15N-Tyr | 192.1 | 145.2 | 20 | 17 |
| Asn | 133.1 | 74.1 | 0.5 | U-13C,15N-Asp | | | 20 | 21 |
| Gln | 147.1 | 130 | 0.5 | U-13C,15N-Gln | 154.1 | 136.0 | 20 | 13 |
| Trp | 205.2 | 188.1 | 3.2 | D5-Trp | 210.0 | 193.0 | 20 | 13 |

**Table S3.** Details of analysis of sugars by LC-MS/MS [HPLC 1200 (Agilent Technologies)-API5000 (AB SCIEX)] in negative ionization mode

| Compound | Q1 | Q3 | RT (min) | DP | CE |
| --- | --- | --- | --- | --- | --- |
| Glucose | 179.1 | 89.0 | 6.7 | -45 | -12 |
| Fructose | 179.11 | 89.0 | 5.6 | -45 | -12 |
| Sucrose | 341.2 | 89.0 | 8.2 | -110 | -24 |
| Trehalose | 341.21 | 89.0 | 8.9 | -110 | -46 |
| Raffinose | 503.1 | 179.1 | 10.5 | -165 | -26 |
| Mannitol | 181.1 | 89.0 | 6.3 | -80 | -18 |
| Sorbitol | 181.1 | 89.0 | 6.0 | -80 | -18 |
| 13-C6-Glucose | 185.1 | 92.0 | 6.7 | -45 | -12 |
| 13-C6-Fructose | 185.11 | 92.0 | 5.6 | -45 | -12 |

**Table S4**. GAMM summary for stem water potential ($\Psi_s$), for abscisic acid (ABA), and salicylic acid (SA) levels.

| Term | edf | F-statistic | P-value |
| --- | --- | --- | --- |
| **Response: $\Psi_s$** | | | |
| s(time): Intact+well-watered | 1.0 | 14.2 | <0.001 |
| s(time): Mock+well-watered | 1.0 | 13.4 | <0.001 |
| s(time): Ep331+well-watered | 1.0 | 18.4 | <0.001 |
| s(time): Ep471+well-watered | 1.7 | 39.0 | <0.001 |
| s(time): Intact+drought/recovery | 11.6 | 88.0 | <0.001 |
| s(time): Mock+drought/recovery | 11.8 | 123.01 | <0.001 |
| s(time): Ep331+drought/recovery | 11.8 | 133.7 | <0.001 |
| s(time): Ep471+drought/recovery | 9.7 | 23.0 | <0.001 |
| **Response: ABA** | | | |
| s(time): Intact+well-watered | 1.0 | 0.03 | 0.8555 |
| s(time): Mock+well-watered | 1.0 | 2.1 | 0.1442 |
| s(time): Ep331+well-watered | 1.5 | 3.5 | 0.1231 |

| | | | |
|---|---|---|---|
| s(time): Ep471+well-watered | 1.0 | 42.5 | <0.001 |
| s(time): Intact+drought/recovery | 4.7 | 19.3 | <0.001 |
| s(time): Mock+drought/recovery | 4.8 | 24.6 | <0.001 |
| s(time): Ep331+drought/recovery | 4.9 | 19.6 | <0.001 |
| s(time): Ep471+drought/recovery | 1.0 | 6.4 | 0.0116 |
| **Response: SA** | | | |
| s(time): Intact+well-watered | 1.0 | 14.7 | <0.001 |
| s(time): Mock+well-watered | 1.0 | 8.3 | 0.0040 |
| s(time): Ep331+well-watered | 1.0 | 6.6 | 0.0107 |
| s(time): Ep471+well-watered | 1.0 | 30.5 | <0.001 |
| s(time): Intact+drought/recovery | 1.0 | 9.8 | 0.0019 |
| s(time): Mock+drought/recovery | 1.0 | 2.5 | 0.1108 |
| s(time): Ep331+drought/recovery | 1.0 | 5.7 | 0.0179 |
| s(time): Ep471+drought/recovery | 1.8 | 10.6 | <0.001 |

**Table S5**. Type III Wald chi-square $\mathcal{X}^2$ test for zero-inflated GLMMs evaluating jasmonic acid (JA) and jasmonic acid-isoleucine (JA-Ile) levels.

| **Term** | $\boldsymbol{\mathcal{X}^2}$ | **df** | **P-value** |
|---|---|---|---|
| **Response: JA** | | | |
| (Inrtercept) | 2.0 | 1 | 0.1578 |
| Inoculum | 0.4 | 3 | 0.9465 |
| Water regime | 0.1 | 1 | 0.7527 |
| ns(time, df = 2) | 0.9 | 2 | 0.6473 |
| Inoculum x Water regime | 0.4 | 3 | 0.9318 |
| Inoculum x ns(time, df = 2) | 9.2 | 6 | 0.1599 |

| | | | |
|---|---|---|---|
| Water regime x ns(time, df = 2) | 0.1 | 2 | 0.9585 |
| Inoculum x Water regime x ns(time, df = 2) | 1.4 | 6 | 0.9626 |
| **Response: JA-Ile** | | | |
| (Inrtercept) | 0.1 | 1 | 0.7211 |
| Inoculum | 5.0 | 3 | 0.1688 |
| Water regime | 1.4 | 1 | 0.2369 |
| ns(time, df = 2) | 7.6 | 2 | 0.2229 |
| Inoculum x Water regime | 9.8 | 3 | 0.0201 |
| Inoculum x ns(time, df = 2) | 31.19 | 6 | <0.001 |
| Water regime x ns(time, df = 2) | 6.2 | 2 | 0.05 |
| Inoculum x Water regime x ns(time, df = 2) | 19.1 | 6 | 0.004 |

ns(time, df =2) means Natural Cubic Spline of the variable time with 2 degrees of freedom.

**Table S6**. Stem water potential ($\Psi s$), stem hydraulic conductivity (Ks), and percentage loss of water-conducting area (PLA) of 4-year-old potted Norway spruce saplings infected with two strains of E. polonica (Ep471 and Ep331), mock inoculum, and intact plant control. Plants were subjected to two water regimes: well-watered or drought until 28 dpi, after which well-watered conditions were restored (recovery phase). PLA was estimated based on µCT scans.

| Plant ID | Inoculum | Water regime | dpi | $\Psi s$ (MPa) | Ks(kg $m^{-1}$ $MPA^{-1}$ $s^{-1}$) | PLA (%) |
|---|---|---|---|---|---|---|
| 2 | Ep331 | well-watered | 28 | -0.325 | 0.108 | 21.89 |
| 33 | Ep331 | well-watered | 28 | -0.417 | 0.147 | 19.79 |
| 54 | Ep331 | well-watered | 28 | -0.322 | 0.150 | 24.86 |
| 5 | Ep331 | drought | 28 | -2.36 | 0.121 | 29.78 |
| 18 | Ep331 | drought | 28 | -2.039 | 0.114 | 25.37 |
| 41 | Ep331 | drought | 28 | -2.221 | 0.397 | 43.77 |
| 13 | Ep471 | well-watered | 28 | -2.11 | 0.016 | 36.60 |
| 56 | Ep471 | well-watered | 28 | -0.378 | 0.115 | 40.58 |
| 60 | Ep471 | well-watered | 28 | -0.57 | 0.155 | 28.62 |
| 37 | Ep471 | drought | 28 | -2.378 | 0.042 | 38.86 |
| 61 | Ep471 | drought | 28 | -3.028 | 0.121 | 36.75 |
| 77 | Ep471 | drought | 28 | -2.468 | 0.003 | 54.54 |
| 1 | Intact | well-watered | 28 | -0.34 | 0.363 | 11.61 |
| 45 | Intact | well-watered | 28 | -0.311 | 0.264 | 8.02 |
| 53 | Intact | well-watered | 28 | -0.526 | 0.484 | 9.86% |
| 8 | Intact | drought | 28 | -2.94 | 0.176 | 25.20 |
| 11 | Intact | drought | 28 | -1.722 | 0.330 | 11.38 |
| 17 | Intact | drought | 28 | -2.4 | 0.209 | 27.33 |
| 3 | Mock | well-watered | 28 | -0.396 | 0.328 | 20.01 |
| 28 | Mock | well-watered | 28 | -0.378 | 0.215 | 11.65 |
| 69 | Mock | well-watered | 28 | -0.321 | 0.185 | 21.23 |
| 29 | Mock | drought | 28 | -2.65 | 0.153 | 24.66 |
| 64 | Mock | drought | 28 | -2.068 | 0.348 | 0.67 |
| 80 | Mock | drought | 28 | -1.72 | 0.228 | 21.70 |
| 16 | Ep331 | well-watered | 40 | -0.48 | 0.096 | 28.64 |
| 21 | Ep331 | well-watered | 40 | -0.62 | 0.175 | 18.62 |
| 26 | Ep331 | well-watered | 40 | -0.28 | 0.205 | 41.67 |
| 46 | Ep331 | well-watered | 40 | -0.493 | 0.073 | 18.72 |
| 57 | Ep331 | well-watered | 40 | -0.392 | 0.089 | 30.78 |
| 71 | Ep331 | well-watered | 40 | -0.4 | 0.051 | 40.59 |
| 75 | Ep331 | well-watered | 40 | -0.54 | 0.035 | 29.32 |
| 10 | Ep331 | drought/recovery | 40 | -0.61 | 0.194 | 22.59 |
| 31 | Ep331 | drought/recovery | 40 | -0.51 | 0.071 | 15.82 |
| 39 | Ep331 | drought/recovery | 40 | -0.67 | 0.122 | 25.99 |
| 50 | Ep331 | drought/recovery | 40 | -0.53 | 0.155 | 34.91 |
| 62 | Ep331 | drought/recovery | 40 | -0.69 | 0.335 | 16.85 |
| 65 | Ep331 | drought/recovery | 40 | -0.45 | 0.099 | 44.49 |

| | | | | | | |
|---|---|---|---|---|---|---|
| 78 | Ep331 | drought/recovery | 40 | -0.56 | 0.156 | 33.31 |
| 4 | Ep471 | well-watered | 40 | < -7 | 0.000 | 98.70 |
| 22 | Ep471 | well-watered | 40 | -0.432 | 0.066 | 35.68 |
| 27 | Ep471 | well-watered | 40 | -1.32 | 0.000 | 53.78 |
| 35 | Ep471 | well-watered | 40 | -0.56 | 0.015 | 28.83 |
| 47 | Ep471 | well-watered | 40 | -1.3 | 0.001 | 34.29 |
| 72 | Ep471 | well-watered | 40 | -1.24 | 0.030 | 28.49 |
| 73 | Ep471 | well-watered | 40 | -3.86 | 0.000 | 72.39 |
| 7 | Ep471 | drought/recovery | 40 | -5.717 | 0.000 | 54.30 |
| 12 | Ep471 | drought/recovery | 40 | -0.62 | 0.083 | 32.05 |
| 19 | Ep471 | drought/recovery | 40 | -1.48 | 0.004 | 61.35 |
| 30 | Ep471 | drought/recovery | 40 | -0.54 | 0.039 | 54.50 |
| 44 | Ep471 | drought/recovery | 40 | -0.49 | 0.154 | 20.12 |
| 52 | Ep471 | drought/recovery | 40 | < -7 | 0.000 | 61.13 |
| 68 | Ep471 | drought/recovery | 40 | -2.69 | 0.000 | 66.62 |
| 15 | Intact | well-watered | 40 | -0.37 | 0.475 | 6.18 |
| 24 | Intact | well-watered | 40 | -0.38 | 0.380 | 10.26 |
| 25 | Intact | well-watered | 40 | -0.476 | 0.335 | 3.28 |
| 36 | Intact | well-watered | 40 | -0.404 | 0.203 | 3.22 |
| 58 | Intact | well-watered | 40 | -0.42 | 0.431 | 6.36 |
| 70 | Intact | well-watered | 40 | -0.43 | 0.152 | 22.96 |
| 74 | Intact | well-watered | 40 | -0.51 | 0.314 | 10.82 |
| 32 | Intact | drought/recovery | 40 | -0.433 | 0.305 | 13.59 |
| 38 | Intact | drought/recovery | 40 | -0.57 | 0.137 | 22.44 |
| 43 | Intact | drought/recovery | 40 | -0.57 | 0.137 | 42.18 |
| 49 | Intact | drought/recovery | 40 | -0.62 | 0.346 | 42.49 |
| 63 | Intact | drought/recovery | 40 | -0.43 | 0.163 | 41.05 |
| 66 | Intact | drought/recovery | 40 | -0.47 | 0.219 | 24.81 |
| 79 | Intact | drought/recovery | 40 | -0.42 | 0.231 | 5.16 |
| 14 | Mock | well-watered | 40 | -0.59 | 0.287 | 14.77 |
| 23 | Mock | well-watered | 40 | -0.38 | 0.104 | 16.62 |
| 34 | Mock | well-watered | 40 | -0.39 | 0.404 | 14.70 |
| 48 | Mock | well-watered | 40 | -0.526 | 0.138 | 23.18 |
| 55 | Mock | well-watered | 40 | -0.57 | 0.284 | 14.76 |
| 59 | Mock | well-watered | 40 | -0.52 | 0.174 | 20.64 |
| 76 | Mock | well-watered | 40 | -0.44 | 0.290 | 18.43 |
| 6 | Mock | drought/recovery | 40 | -0.51 | 0.226 | 25.33 |
| 9 | Mock | drought/recovery | 40 | -0.45 | 0.237 | 11.74 |
| 20 | Mock | drought/recovery | 40 | -0.76 | 0.070 | 50.50 |
| 40 | Mock | drought/recovery | 40 | -0.32 | 0.254 | 27.31 |
| 42 | Mock | drought/recovery | 40 | -0.502 | 0.220 | 26.64 |
| 51 | Mock | drought/recovery | 40 | -0.54 | 0.197 | 26.26 |
| 67 | Mock | drought/recovery | 40 | -0.54 | 0.239 | 13.72 |

**Table S7**. Variable contribution along PC1, PC2, and PC3 of saccharides and amino acids in phloem, xylem and needle sap of 4-year-old potted Norway spruce trees infected with Ep471, Ep331, mock inoculum, and intact control plants.

| Metabolite | Sap sample | Dim 1 | Dim 2 | Dim 3 | Contribution | | |
| --- | --- | --- | --- | --- | --- | --- | --- |
| | | | | | **PC1 (%)** | **PC2 (%)** | **PC3 (%)** |
| Fructose | Phloem | 0.0260 | 0.2053 | -0.7588 | 0.00 | 0.31 | 6.58 |
| Glucose | Phloem | 0.0520 | 0.2792 | -0.6706 | 0.02 | 0.57 | 5.14 |
| Arg | Xylem | 0.4207 | 0.3489 | -0.6612 | 1.00 | 0.89 | 5.00 |
| Asp | Phloem | 0.3517 | 0.2575 | -0.6339 | 0.70 | 0.49 | 4.59 |
| Mannitol | Phloem | 0.0024 | -0.0514 | 0.6249 | 0.00 | 0.02 | 4.46 |
| Arg | Phloem | 0.2303 | 0.3920 | -0.6020 | 0.30 | 1.12 | 4.14 |
| Raffinose | Phloem | 0.3147 | 0.3486 | -0.6012 | 0.56 | 0.89 | 4.13 |
| Fructose | Xylem | 0.4709 | 0.4409 | -0.5914 | 1.26 | 1.42 | 4.00 |
| Glucose | Xylem | 0.5010 | 0.4562 | -0.5542 | 1.42 | 1.52 | 3.51 |
| Leu | Phloem | 0.5241 | -0.1464 | 0.5530 | 1.56 | 0.16 | 3.50 |
| Ile | Phloem | 0.6192 | -0.1105 | 0.5528 | 2.18 | 0.09 | 3.49 |
| Asp | Xylem | 0.5435 | 0.2403 | -0.5368 | 1.68 | 0.42 | 3.29 |
| Phe | Phloem | 0.5238 | -0.1046 | 0.5036 | 1.56 | 0.08 | 2.90 |
| Leu | Xylem | 0.6629 | 0.0148 | 0.4545 | 2.49 | 0.00 | 2.36 |
| Lys | Xylem | 0.6563 | 0.1420 | 0.4314 | 2.44 | 0.15 | 2.13 |
| Raffinose | Xylem | 0.3552 | 0.3752 | -0.4222 | 0.72 | 1.03 | 2.04 |
| Asp | Needle | 0.0086 | 0.5954 | -0.3982 | 0.00 | 2.60 | 1.81 |
| Val | Xylem | 0.7343 | 0.0671 | 0.3865 | 3.06 | 0.03 | 1.71 |
| Trp | Needle | -0.0750 | 0.7081 | 0.3845 | 0.03 | 3.67 | 1.69 |
| GABA | Phloem | 0.4890 | 0.1126 | -0.3768 | 1.36 | 0.09 | 1.62 |
| Gln | Xylem | 0.6506 | 0.2854 | -0.3715 | 2.40 | 0.60 | 1.58 |
| Val | Phloem | 0.6789 | -0.0610 | 0.3701 | 2.62 | 0.03 | 1.57 |
| Ile | Xylem | 0.7751 | -0.0099 | 0.3672 | 3.41 | 0.00 | 1.54 |
| Ser | Needle | -0.2126 | 0.7352 | 0.3575 | 0.26 | 3.96 | 1.46 |
| Ile | Needle | -0.4029 | 0.6963 | 0.3547 | 0.92 | 3.55 | 1.44 |
| Phe | Xylem | 0.6969 | 0.0261 | 0.3534 | 2.76 | 0.00 | 1.43 |
| Thr | Needle | -0.3288 | 0.7902 | 0.3405 | 0.61 | 4.57 | 1.33 |
| Glu | Phloem | 0.6008 | -0.0279 | -0.3285 | 2.05 | 0.01 | 1.23 |
| Leu | Needle | -0.4510 | 0.6937 | 0.3184 | 1.15 | 3.52 | 1.16 |
| His | Needle | -0.2202 | 0.8186 | 0.3045 | 0.28 | 4.91 | 1.06 |
| Mannitol | Xylem | 0.3364 | -0.3053 | 0.2936 | 0.64 | 0.68 | 0.99 |
| Tyr | Phloem | 0.5791 | 0.0312 | 0.2728 | 1.90 | 0.01 | 0.85 |
| Tyr | Needle | -0.2907 | 0.6687 | 0.2711 | 0.48 | 3.27 | 0.84 |
| Tyr | Xylem | 0.7485 | 0.0929 | 0.2697 | 3.18 | 0.06 | 0.83 |
| Gln | Phloem | 0.5582 | 0.2137 | -0.2643 | 1.77 | 0.33 | 0.80 |
| Val | Needle | -0.4306 | 0.7258 | 0.2624 | 1.05 | 3.86 | 0.79 |
| Thr | Xylem | 0.7818 | 0.2119 | 0.2552 | 3.47 | 0.33 | 0.74 |
| Trp | Phloem | 0.4098 | 0.1498 | 0.2475 | 0.95 | 0.16 | 0.70 |
| Mannitol | Needle | -0.2409 | 0.0512 | 0.2442 | 0.33 | 0.02 | 0.68 |

| | | | | | | | |
|---|---|---|---|---|---|---|---|
| Pro | Xylem | 0.7009 | 0.3857 | -0.2386 | 2.79 | 1.09 | 0.65 |
| Ser | Phloem | 0.6838 | 0.0033 | 0.2349 | 2.65 | 0.00 | 0.63 |
| unk_raffinose | Needle | -0.2922 | 0.1184 | 0.2219 | 0.48 | 0.10 | 0.56 |
| Pro | Phloem | 0.5655 | 0.3086 | -0.2164 | 1.81 | 0.70 | 0.54 |
| Met | Phloem | 0.3520 | 0.0147 | -0.2161 | 0.70 | 0.00 | 0.53 |
| Asn | Phloem | 0.6308 | -0.0432 | 0.2148 | 2.26 | 0.01 | 0.53 |
| Sucrose | Xylem | 0.3826 | 0.2715 | -0.2120 | 0.83 | 0.54 | 0.51 |
| Sucrose | Phloem | -0.0411 | -0.2645 | 0.2088 | 0.01 | 0.51 | 0.50 |
| GABA | Xylem | 0.7989 | 0.1779 | -0.2074 | 3.62 | 0.23 | 0.49 |
| Phe | Needle | -0.2077 | 0.5994 | 0.2050 | 0.24 | 2.63 | 0.48 |
| Ser | Xylem | 0.8402 | 0.1695 | 0.2050 | 4.01 | 0.21 | 0.48 |
| Thr | Phloem | 0.6868 | 0.0536 | 0.2023 | 2.68 | 0.02 | 0.47 |
| Trehalose | Xylem | 0.1315 | -0.3889 | 0.1908 | 0.10 | 1.11 | 0.42 |
| Asn | Needle | -0.2368 | 0.6954 | 0.1893 | 0.32 | 3.54 | 0.41 |
| Gln | Needle | -0.2368 | 0.6954 | 0.1893 | 0.32 | 3.54 | 0.41 |
| Trp | Xylem | 0.7341 | 0.1007 | 0.1841 | 3.06 | 0.07 | 0.39 |
| Sorbitol | Needle | 0.0862 | 0.0312 | 0.1751 | 0.04 | 0.01 | 0.35 |
| Glucose | Needle | -0.1989 | 0.5004 | 0.1620 | 0.22 | 1.83 | 0.30 |
| Fructose | Needle | -0.2181 | 0.4781 | 0.1516 | 0.27 | 1.67 | 0.26 |
| Ala | Xylem | 0.8396 | 0.0535 | 0.1510 | 4.00 | 0.02 | 0.26 |
| Met | Needle | -0.0572 | 0.7815 | 0.1496 | 0.02 | 4.47 | 0.26 |
| Glu | Needle | -0.1682 | 0.6349 | 0.1443 | 0.16 | 2.95 | 0.24 |
| Trehalose | Phloem | -0.1136 | -0.2489 | -0.1366 | 0.07 | 0.45 | 0.21 |
| Lys | Needle | -0.1419 | 0.8724 | 0.1271 | 0.11 | 5.57 | 0.18 |
| Asn | Xylem | 0.6610 | 0.1667 | 0.1181 | 2.48 | 0.20 | 0.16 |
| unk | Phloem | -0.2189 | -0.1541 | -0.1171 | 0.27 | 0.17 | 0.16 |
| GABA | Needle | -0.1433 | 0.8147 | -0.1101 | 0.12 | 4.86 | 0.14 |
| Sucrose | Needle | -0.1462 | 0.4145 | -0.0901 | 0.12 | 1.26 | 0.09 |
| Lys | Phloem | 0.5735 | 0.0579 | -0.0709 | 1.87 | 0.02 | 0.06 |
| His | Xylem | 0.7385 | 0.3281 | 0.0671 | 3.09 | 0.79 | 0.05 |
| Arg | Needle | 0.0898 | 0.7965 | 0.0617 | 0.05 | 4.64 | 0.04 |
| unk_raffinose | Xylem | 0.0123 | 0.1036 | 0.0563 | 0.00 | 0.08 | 0.04 |
| Pro | Needle | -0.0820 | 0.8807 | 0.0557 | 0.04 | 5.68 | 0.04 |
| Raffinose | Needle | -0.3002 | 0.3177 | -0.0442 | 0.51 | 0.74 | 0.02 |
| His | Phloem | 0.6127 | 0.2154 | 0.0433 | 2.13 | 0.34 | 0.02 |
| Sorbitol | Xylem | 0.0281 | -0.0368 | 0.0249 | 0.00 | 0.01 | 0.01 |
| Met | Xylem | 0.6595 | 0.1752 | -0.0056 | 2.47 | 0.22 | 0.00 |
| Ala | Needle | -0.2290 | 0.7332 | -0.0050 | 0.30 | 3.94 | 0.00 |
| Ala | Phloem | 0.7498 | -0.1131 | -0.0034 | 3.19 | 0.09 | 0.00 |
| Sorbitol | Phloem | -0.0598 | 0.1690 | 0.0006 | 0.02 | 0.21 | 0.00 |

**Table S8**. Variable contribution along PC1 and PC2 of saccharides and amino acids in phloem and xylem tissue of ~60-year-old Norway spruce trees infected with Ep471, Ep331, and mock inoculum.

| Metabolite | Sap sample | Dim 1 | Dim 2 | Contribution | |
| --- | --- | --- | --- | --- | --- |
| | | | | **PC1 (%)** | **PC2 (%)** |
| Glu | Phloem | 0.9294 | -0.0598 | 5.25 | 0.03 |
| Gln | Phloem | 0.9160 | -0.0563 | 5.10 | 0.03 |
| Thr | Phloem | 0.9133 | 0.1117 | 5.07 | 0.11 |
| Asp | Phloem | 0.9085 | -0.1208 | 5.02 | 0.12 |
| Sucrose | Phloem | 0.8985 | 0.0679 | 4.91 | 0.04 |
| Asn | Phloem | 0.8728 | -0.0692 | 4.63 | 0.04 |
| Met | Phloem | 0.8714 | -0.0482 | 4.62 | 0.02 |
| Val | Phloem | 0.8689 | 0.1872 | 4.59 | 0.30 |
| Ser | Phloem | 0.8501 | 0.0723 | 4.40 | 0.04 |
| Mannitol | Phloem | -0.8263 | 0.1601 | 4.15 | 0.22 |
| Ile | Phloem | 0.8201 | 0.2708 | 4.09 | 0.62 |
| Ala | Phloem | 0.8065 | 0.3646 | 3.96 | 1.13 |
| Pro | Phloem | 0.7830 | 0.2595 | 3.73 | 0.57 |
| His | Phloem | 0.7796 | -0.0785 | 3.70 | 0.05 |
| Raffinose | Phloem | 0.7631 | -0.0725 | 3.54 | 0.04 |
| Mannitol | Xylem | -0.7559 | 0.2860 | 3.48 | 0.70 |
| Fructose | Phloem | 0.7463 | 0.0468 | 3.39 | 0.02 |
| Lys | Xylem | -0.6746 | 0.5965 | 2.77 | 3.03 |
| Phe | Phloem | 0.6424 | 0.3453 | 2.51 | 1.01 |
| Sucrose | Xylem | 0.6106 | -0.0380 | 2.27 | 0.01 |
| GABA | Phloem | 0.5917 | 0.1825 | 2.13 | 0.28 |
| Raffinose | Xylem | 0.5631 | 0.2390 | 1.93 | 0.49 |
| Trp | Xylem | -0.5456 | 0.5745 | 1.81 | 2.81 |
| Fructose | Xylem | 0.5286 | 0.1325 | 1.70 | 0.15 |
| Glucose | Xylem | 0.4833 | 0.4027 | 1.42 | 1.38 |
| Arg | Phloem | 0.4471 | 0.0572 | 1.22 | 0.03 |
| Asp | Xylem | 0.4204 | 0.6107 | 1.07 | 3.17 |
| Gln | Xylem | 0.3986 | 0.4943 | 0.97 | 2.08 |
| Leu | Phloem | 0.3719 | 0.4685 | 0.84 | 1.87 |
| Tyr | Xylem | -0.3597 | 0.8175 | 0.79 | 5.68 |
| Phe | Xylem | -0.3257 | 0.8713 | 0.65 | 6.46 |
| Lys | Phloem | 0.3248 | 0.2517 | 0.64 | 0.54 |
| Leu | Xylem | -0.3091 | 0.8627 | 0.58 | 6.33 |
| His | Xylem | -0.2909 | 0.6519 | 0.51 | 3.61 |
| Ser | Xylem | 0.2576 | 0.8022 | 0.40 | 5.47 |
| Glucose | Phloem | 0.2523 | 0.1584 | 0.39 | 0.21 |
| Trp | Phloem | -0.2451 | -0.3348 | 0.37 | 0.95 |
| Thr | Xylem | -0.2375 | 0.9483 | 0.34 | 7.65 |
| Val | Xylem | -0.2255 | 0.9198 | 0.31 | 7.19 |

| | | | | | |
|---|---|---|---|---|---|
| Ile | Xylem | -0.1886 | 0.9225 | 0.22 | 7.24 |
| GABA | Xylem | 0.1649 | 0.8921 | 0.17 | 6.77 |
| Pro | Xylem | 0.1507 | 0.7921 | 0.14 | 5.33 |
| Tyr | Phloem | 0.1111 | 0.3817 | 0.08 | 1.24 |
| Met | Xylem | -0.0973 | 0.6331 | 0.06 | 3.41 |
| Arg | Xylem | -0.0934 | 0.6932 | 0.05 | 4.09 |
| Asn | Xylem | 0.0836 | 0.4221 | 0.04 | 1.51 |
| Ala | Xylem | 0.0141 | 0.8356 | 0.00 | 5.94 |

**(a)**

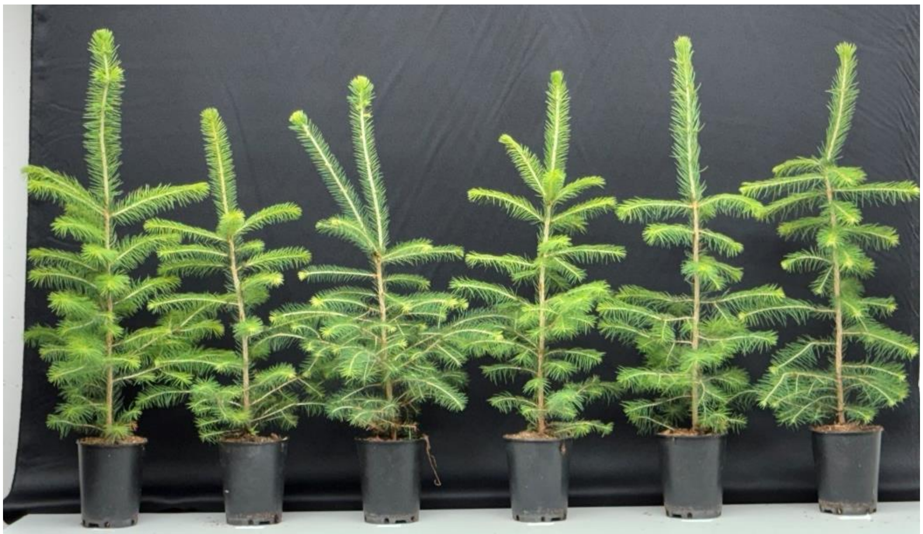

**(b)**

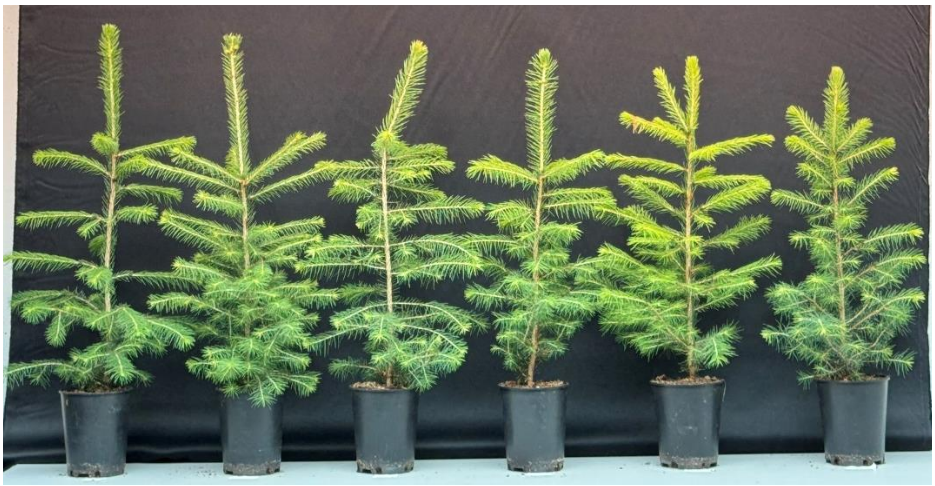

**(c)**

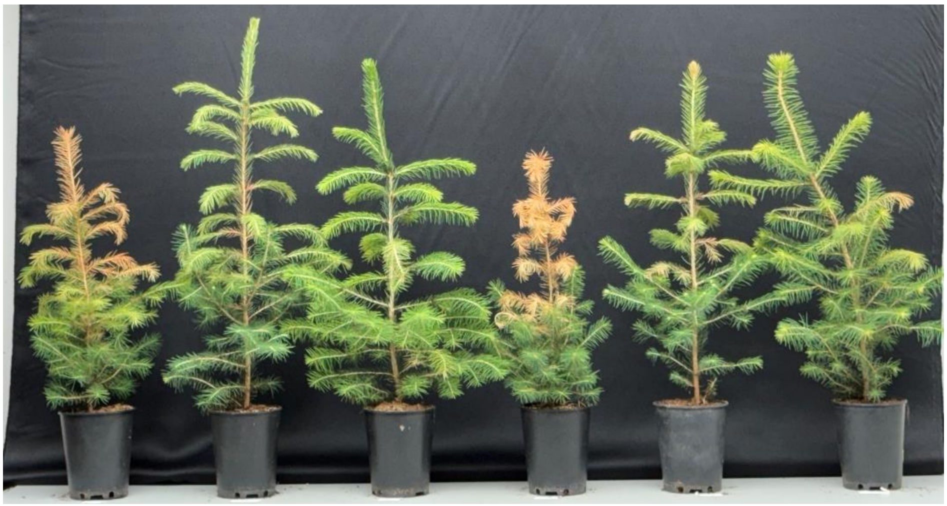

**Fig. S1**. Four-year-old potted Norway spruce trees inoculated with (**a**) sterile phloem stick (mock inoculation), (**b**) *E. polonica* 331, and (**c**) *E. polonica* 471 at 28 days post-inoculation.

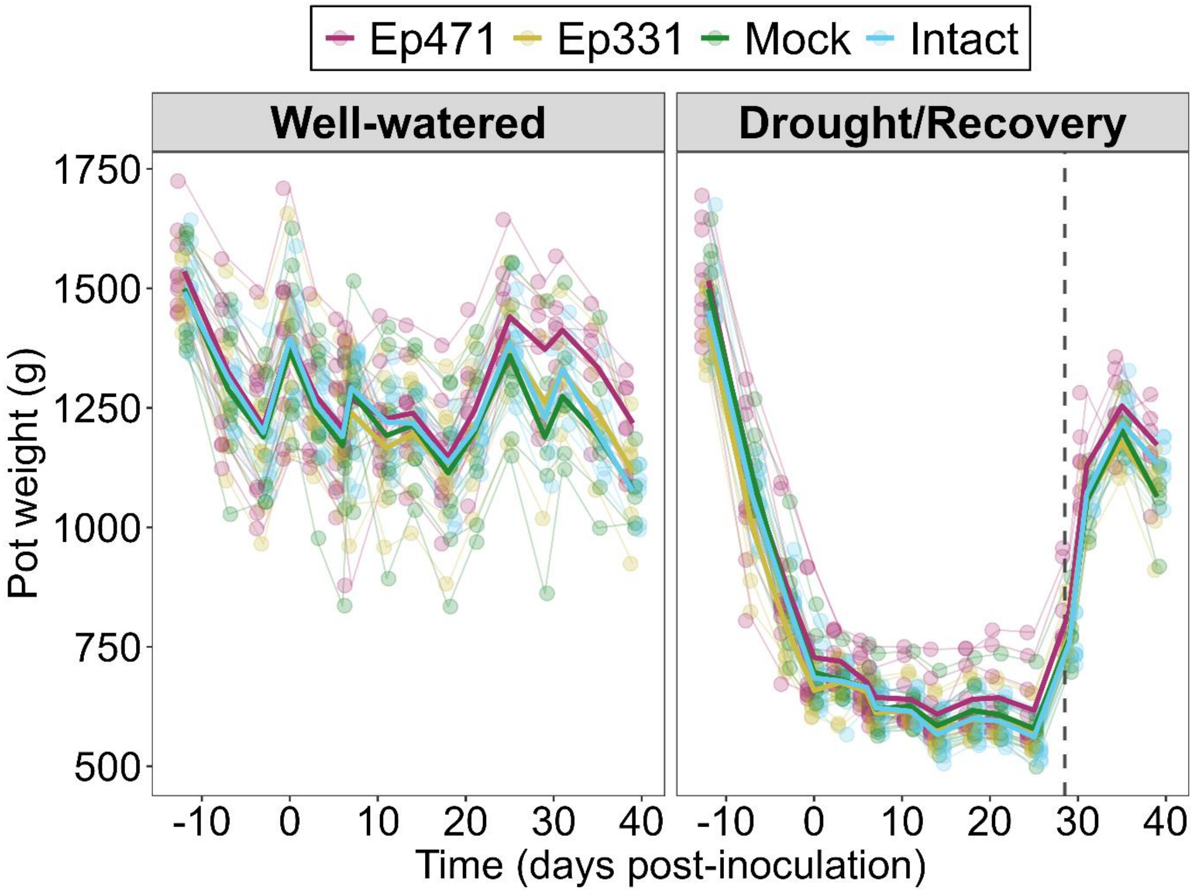


**Fig. S2**. Pot weight of 4-year-old potted Norway Spruce trees inoculated with two strains of *E. polonica* (Ep471 and Ep331), mock inoculation (Mock), and intact plant control (Intact). Plants were subjected to two water regimes: well-watered or drought until 28 days post-inoculation (vertical dashed line), after which well-watered conditions were restored (recovery phase). The drought condition started 12 days before inoculation. Raw data points are shown. Highlighted solid lines represent the mean of each treatment. $n = 7$ to 10 per treatment.

**(a)**

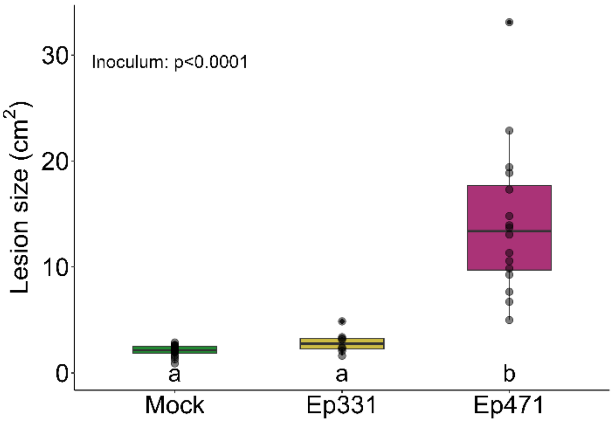


**(b)**

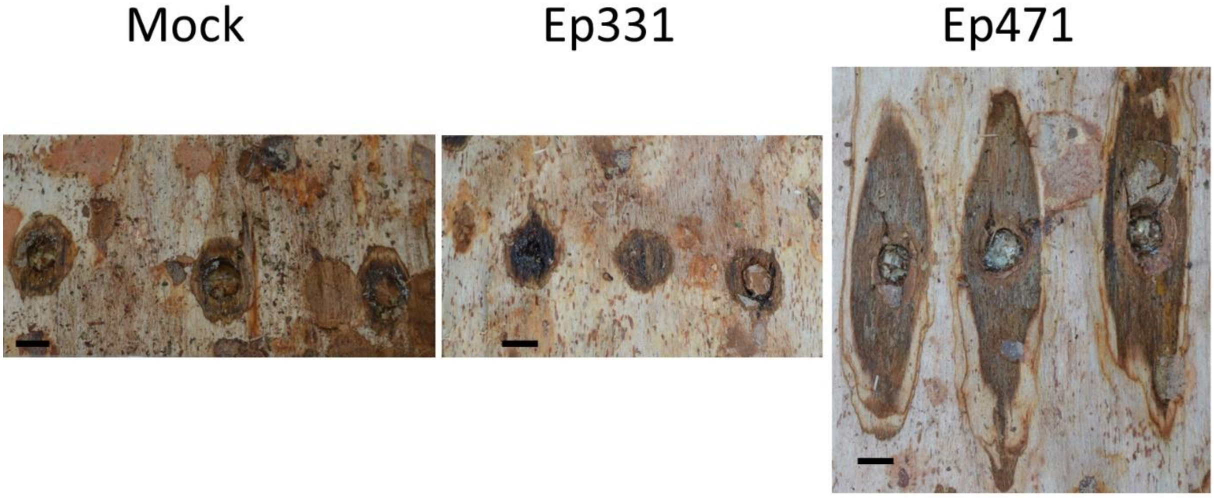


**(c)**

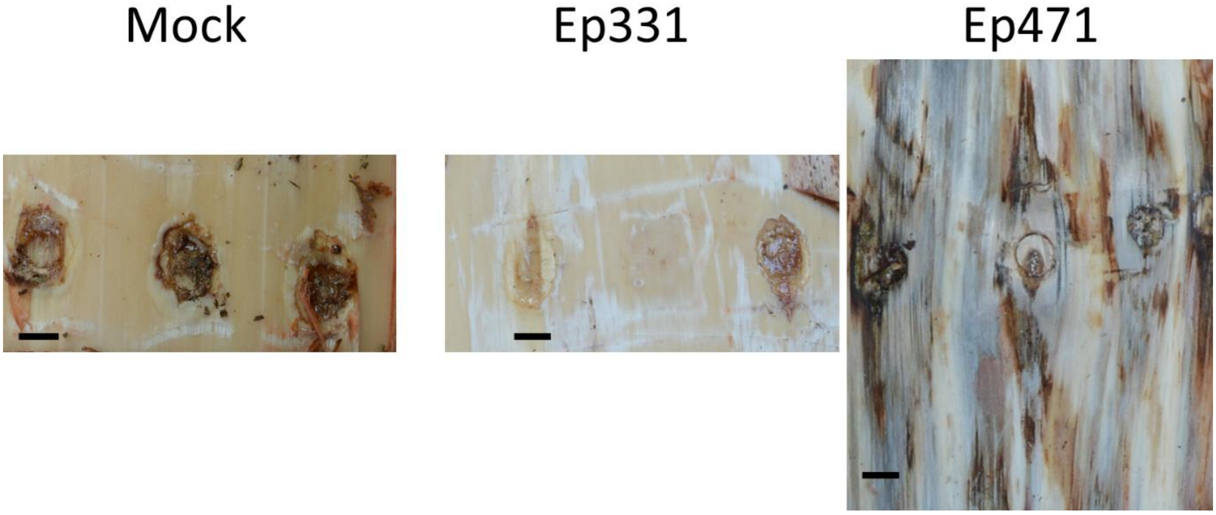


**Fig. S3**. Lesions produced in ~60-year-old Norway Spruce trees 8 weeks after inoculation with two strains of *E. polonica* (Ep471 and Ep331) and a mock inoculum (Mock). (**a**) Lesion size in $cm^2$. (**b**) Necrotic phloem lesion. (**c**) Sapwood lesion. In (**a**), different letters indicate significant differences between groups ($p < 0.05$) based on estimated marginal means with Tukey’s HSD adjustment following a GLS model accounting for heterogeneous variances among treatments. $n = 8$ for Ep331 and 16 for Ep471 and Mock. Scale bars: 1 cm in (**b**, **c**).

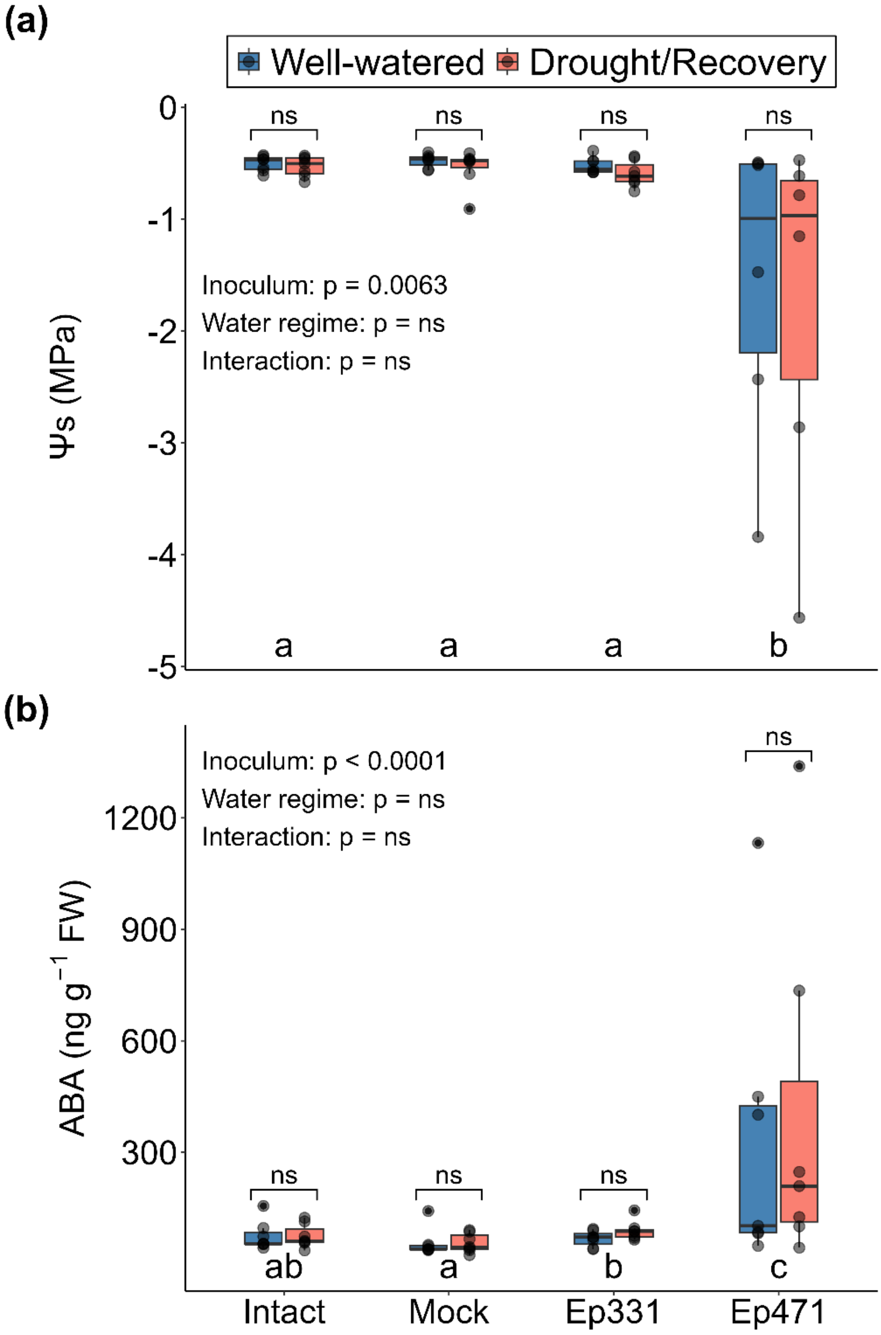


**Fig. S4**. Stem water potential ($\Psi_s$, **a**) and abscisic acid levels (ABA, **b**) in 4-year-old potted Norway Spruce trees inoculated with two strains of *E. polonica* (Ep471 and Ep331), mock inoculum (Mock), and intact plant control (Intact) at 40 days post-inoculation (dpi). Plants were subjected to two water regimes: well-watered or drought until 28 dpi, after which well-watered conditions were restored (recovery phase). Different letters indicate significant differences between treatments ($p < 0.05$) based on estimated marginal means with Tukey’s HSD adjustment following a GLS model accounting for heterogeneous variances among treatments. No significant interaction was detected; therefore, only the main effect of the inoculum was evaluated. Horizontal brackets indicate pairwise contrasts between both water regime groups (*$p<0.05$, ns: not significant). $n$ = 6-7 per treatment.

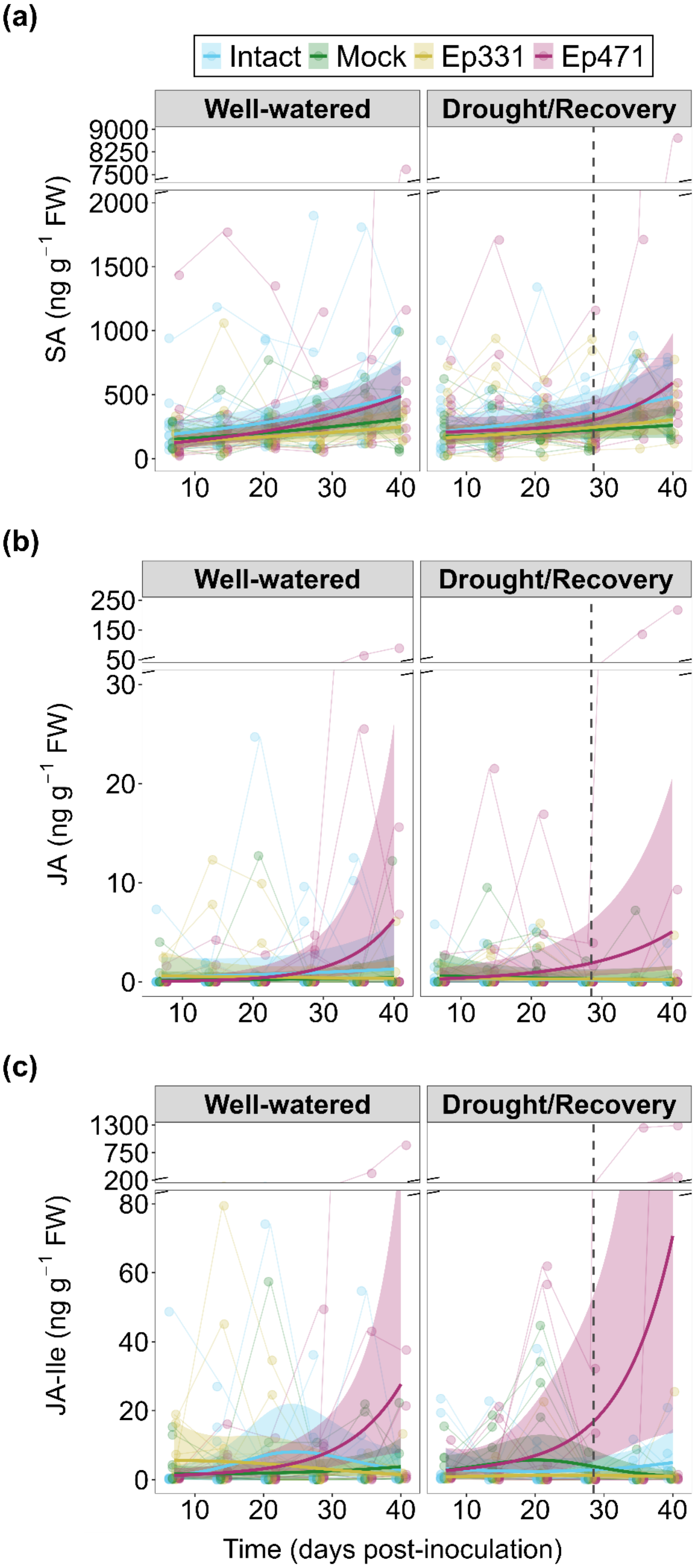

(a)
Intact
Mock
Ep331
Ep471
Well-watered
Drought/Recovery
SA (ng $g^{-1}$ FW)
9000
8250
7500
2000
1500
1000
500
0
10 20 30 40
10 20 30 40
(b)
Well-watered
Drought/Recovery
JA (ng $g^{-1}$ FW)
250
150
50
30
20
10
0
10 20 30 40
10 20 30 40
(c)
Well-watered
Drought/Recovery
JA-Ile (ng $g^{-1}$ FW)
1300
750
200
80
60
40
20
0
10 20 30 40
10 20 30 40
Time (days post-inoculation)

**Fig. S5.** Dynamics of salicylic acid (SA, **a**), jasmonic acid (JA, **b**) and jasmonic acid-Isoleucine (JA-Ile, **c**) concentrations in 4-year-old potted Norway Spruce trees inoculated with two strains of *E. polonica* (Ep471 and Ep331), mock inoculum (Mock), and intact plant control (Intact). Plants were subjected to two water regimes: well-watered or drought until 28 days post-inoculation (vertical dashed line), after which well-watered conditions were restored (recovery phase). The drought condition started 12 days before inoculation. In (**a**), raw data points are shown alongside smooth trend lines estimated from a GAMM with a random effect included for individual trees to account for repeated measures. In (**b**, **c**), raw data points are shown alongside smooth trend lines estimated from a GLMM selected to accommodate zero-inflation. Shaded areas indicate the 95% confidence intervals. $n$ = 7 to 10 per treatment.

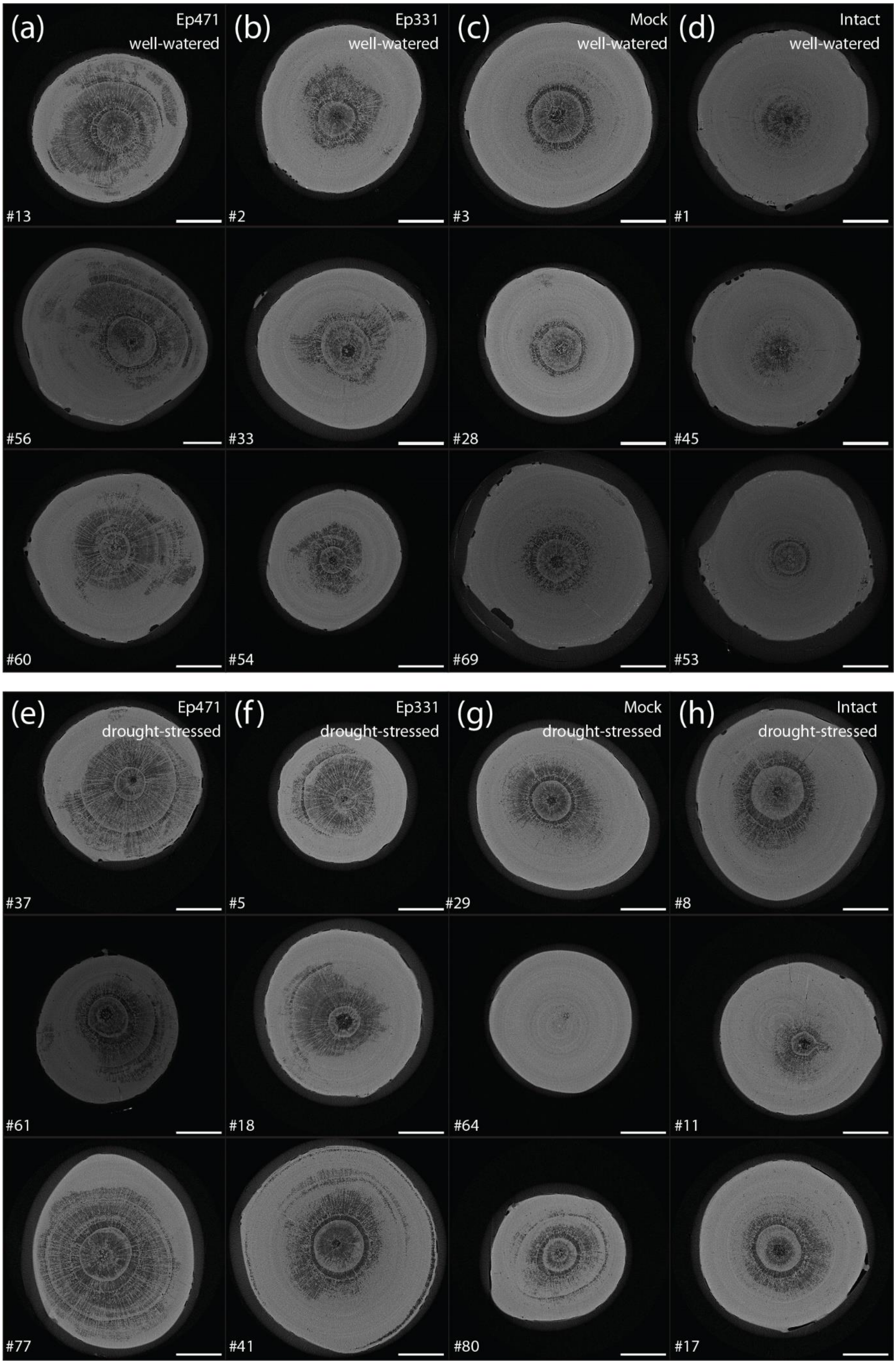

(a) Ep471 well-watered
#13
#56
#60
(b) Ep331 well-watered
#2
#33
#54
(c) Mock well-watered
#3
#28
#69
(d) Intact well-watered
#1
#45
#53
(e) Ep471 drought-stressed
#37
#61
#77
(f) Ep331 drought-stressed
#5
#18
#41
(g) Mock drought-stressed
#29
#64
#80
(h) Intact drought-stressed
#8
#11
#17

**Fig. S6.** Transverse X-ray micro-computed tomographic (µCT) images of representative debarked 4-year-old Norway spruce stems at 28 days post-inoculation (dpi). Saplings infected with Ep471 (**a**, **e**), Ep331 (**b**, **f**), mock inoculation (**c**, **g**), and intact control (**d**, **h**). Plants were subjected to two water regimes: well-watered (**a**-**d**) or drought (**e**-**h**). Embolized tracheids appear black, while water-filled tracheids appear light gray. Micro-CT images were performed on a section ~1 cm further above the inoculation site. Percentage loss of water-conducting area are displayed in Supplementary Table S7.

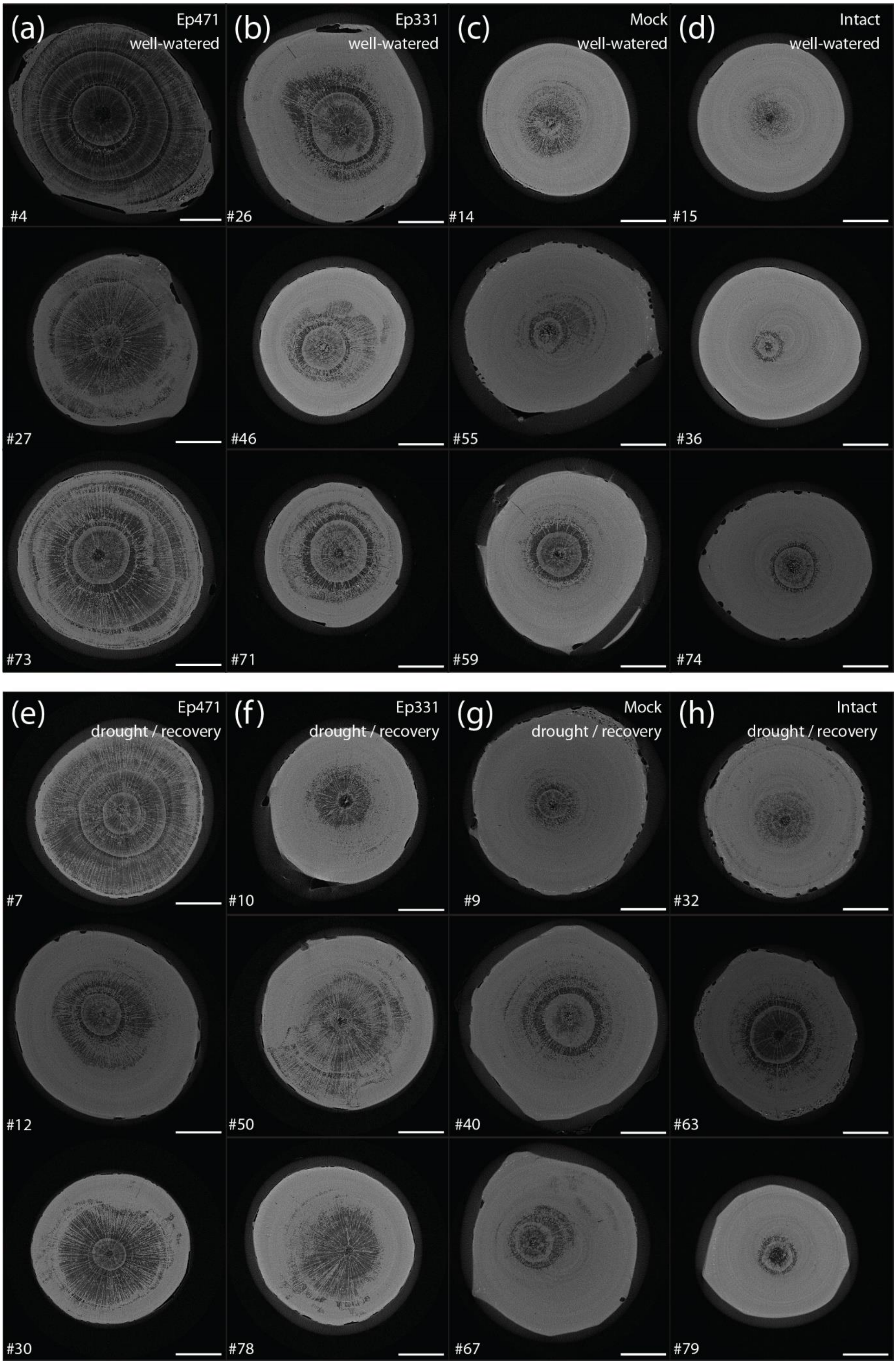

(a) Ep471 well-watered
#4
#27
#73
(b) Ep331 well-watered
#26
#46
#71
(c) Mock well-watered
#14
#55
#59
(d) Intact well-watered
#15
#36
#74
(e) Ep471 drought / recovery
#7
#12
#30
(f) Ep331 drought / recovery
#10
#50
#78
(g) Mock drought / recovery
#9
#40
#67
(h) Intact drought / recovery
#32
#63
#79

**Fig. S7.** Transverse X-ray micro-computed tomographic (μCT) images of representative debarked 4-year-old Norway spruce stems at 42 days post-inoculation (dpi). Saplings infected with Ep471 (**a**, **e**), Ep331 (**b**, **f**), mock inoculation (**c**, **g**), and intact control (**d**, **h**). Plants were subjected to two water regimes: well-watered (**a**-**d**) or drought until 28 dpi, after which well-watered conditions were restored (**e**-**h**). Embolized tracheids appear black, while water-filled tracheids appear light gray. Micro-CT images were performed on a section ~1 cm further above the inoculation site. Percentage loss of water-conducting area are displayed in Supplementary Table S7.

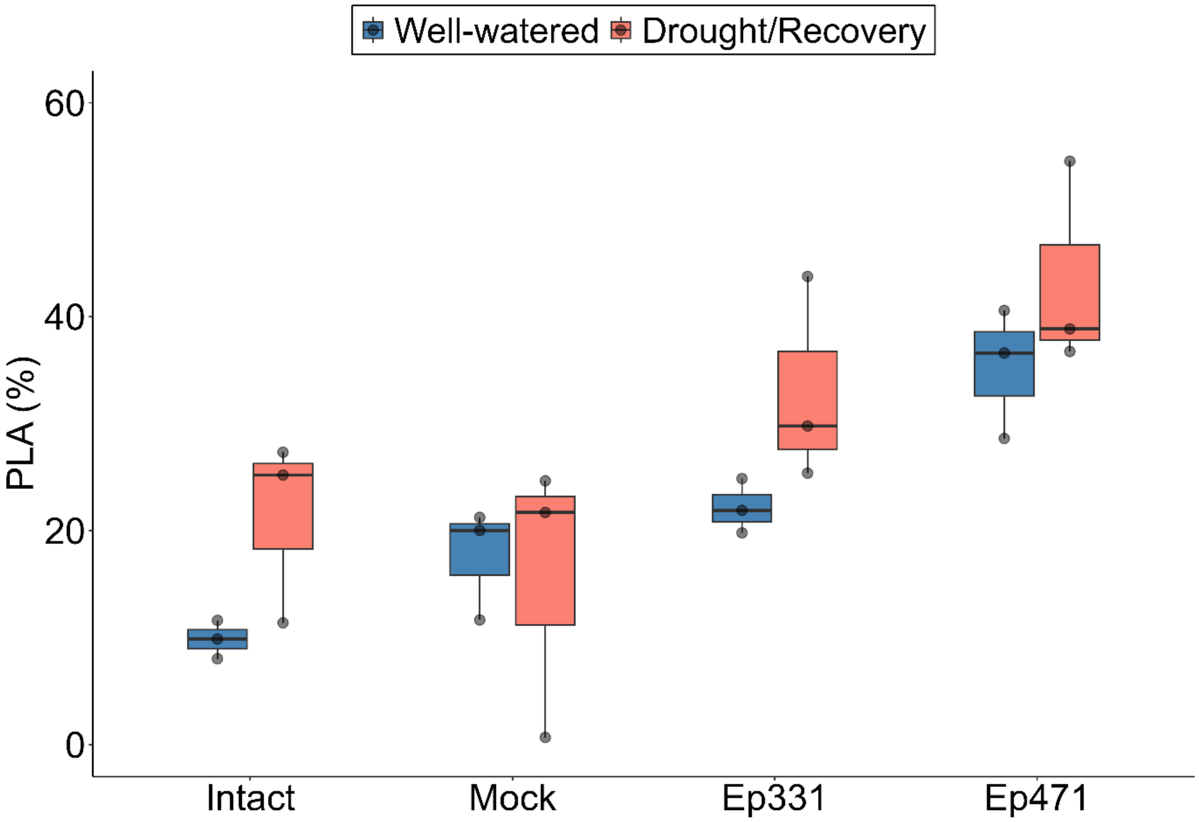


**Fig. S8.** Percentage loss of water-conducting area (PLA) in 4-year-old potted Norway Spruce trees inoculated with two strains of *E. polonica* (Ep471 and Ep331), mock inoculum (Mock), and intact plant control (Intact) at 28 days post-inoculation (dpi). Plants were subjected to two water regimes: well-watered or drought. $n = 3$ per treatment.

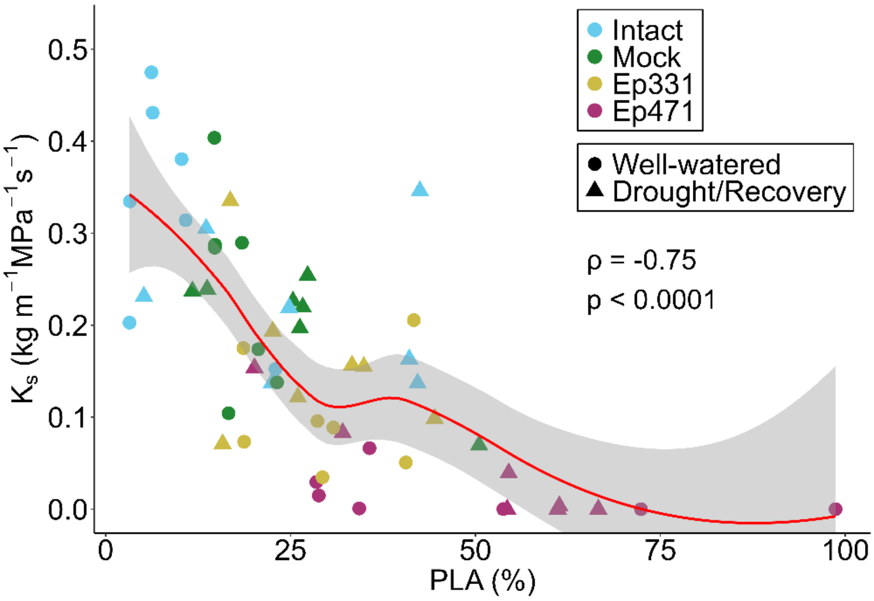


**Fig. S9**. Correlation between percentage loss of water-conducting area (PLA) and stem xylem hydraulic conductivity ($K_s$) of 4-year-old potted Norway Spruce trees inoculated with two strains of *E. polonica* (Ep471 and Ep331), mock inoculum (Mock), and intact plant control (Intact) at 40 days post-inoculation (dpi). Plants were subjected to two water regimes: well-watered or drought until 28 dpi, after which well-watered conditions were restored (recovery phase). Points represent individual Norway Spruce saplings (n = 56). The red line represents a locally estimated scatterplot smoothing (LOESS) trend, and the shaded area indicate the 95% confidence intervals. Spearman’s rank correlation (ρ) and the associated p-value are depicted on the plot.

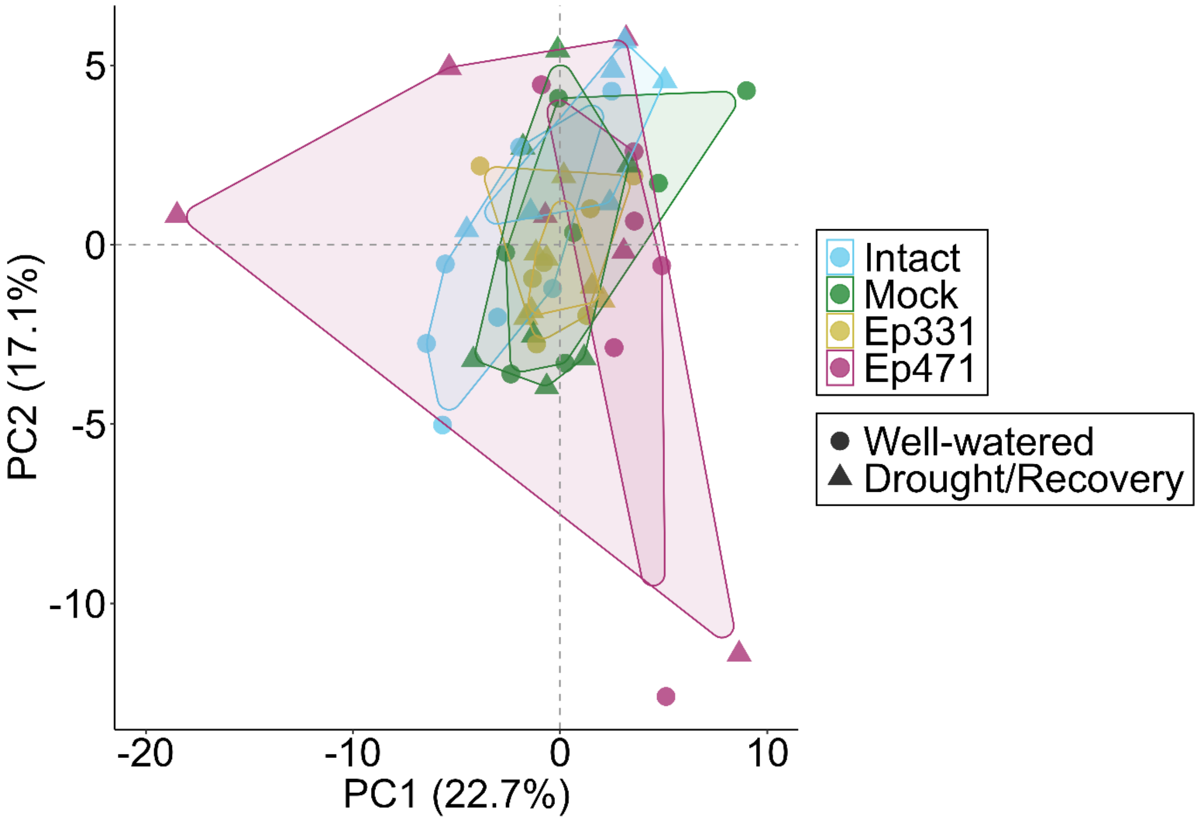



**Fig. S10**. Principal Component Analysis (PCA) of saccharide and amino acid concentrations in sap samples of 4-year-old potted Norway Spruce trees inoculated with two strains of *E. polonica* (Ep471 and Ep331), mock inoculum (Mock), and intact plant control (Intact) at 40 days post-inoculation (dpi). The score plot is presented as the combination of PC1 (22.3% variance) and PC2 (17.3% variance). The score plot for PC1 and PC3 is depicted in Fig. 6a. Hulls represent the boundaries of each treatment. Individual points represent biological replicates. $n$ = 6-7 per treatment.

**(a)**

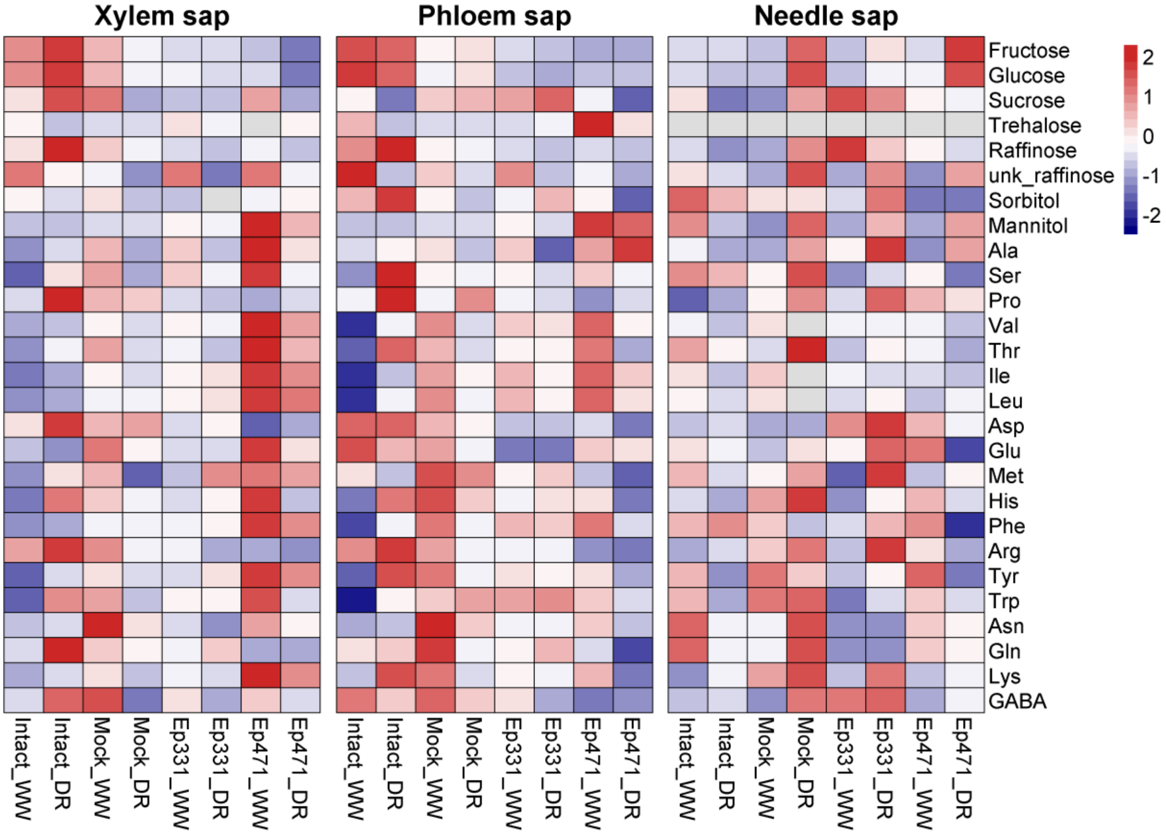


**(b)**

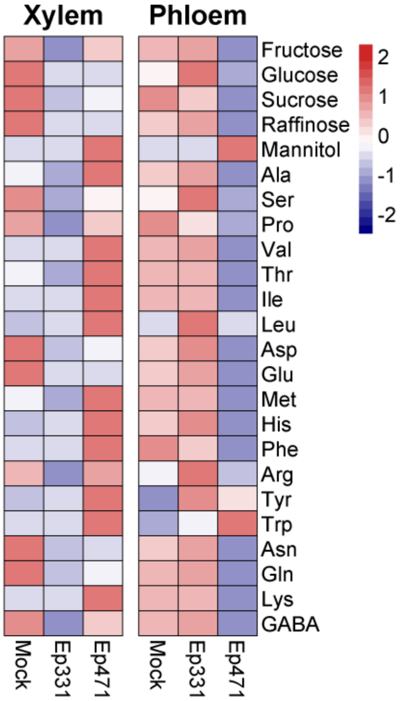


**Fig. S11**. Heatmap of saccharide and amino acid concentrations in sap samples of 4-year-old potted (**a**) or tissue of ~60-year-old (**b**) Norway spruce trees inoculated with two strains of *E. polonica* (Ep471 and Ep331) and mock inoculum (Mock). In (**a**), metabolite concentrations were also assessed in intact control plants (Intact). Plants were subjected to two water regimes: well-watered (WW) or drought until 28 dpi, after which well-watered conditions were restored (DR). $n$ = 7–8 per treatment. In (**b**), $n$ = 7–8 for Ep331-infected trees, 10–16 for Ep471- and mock-inoculated adult trees. The color scale represents row Z-scores, indicating relative metabolite abundance (blue = low level; red = high level).

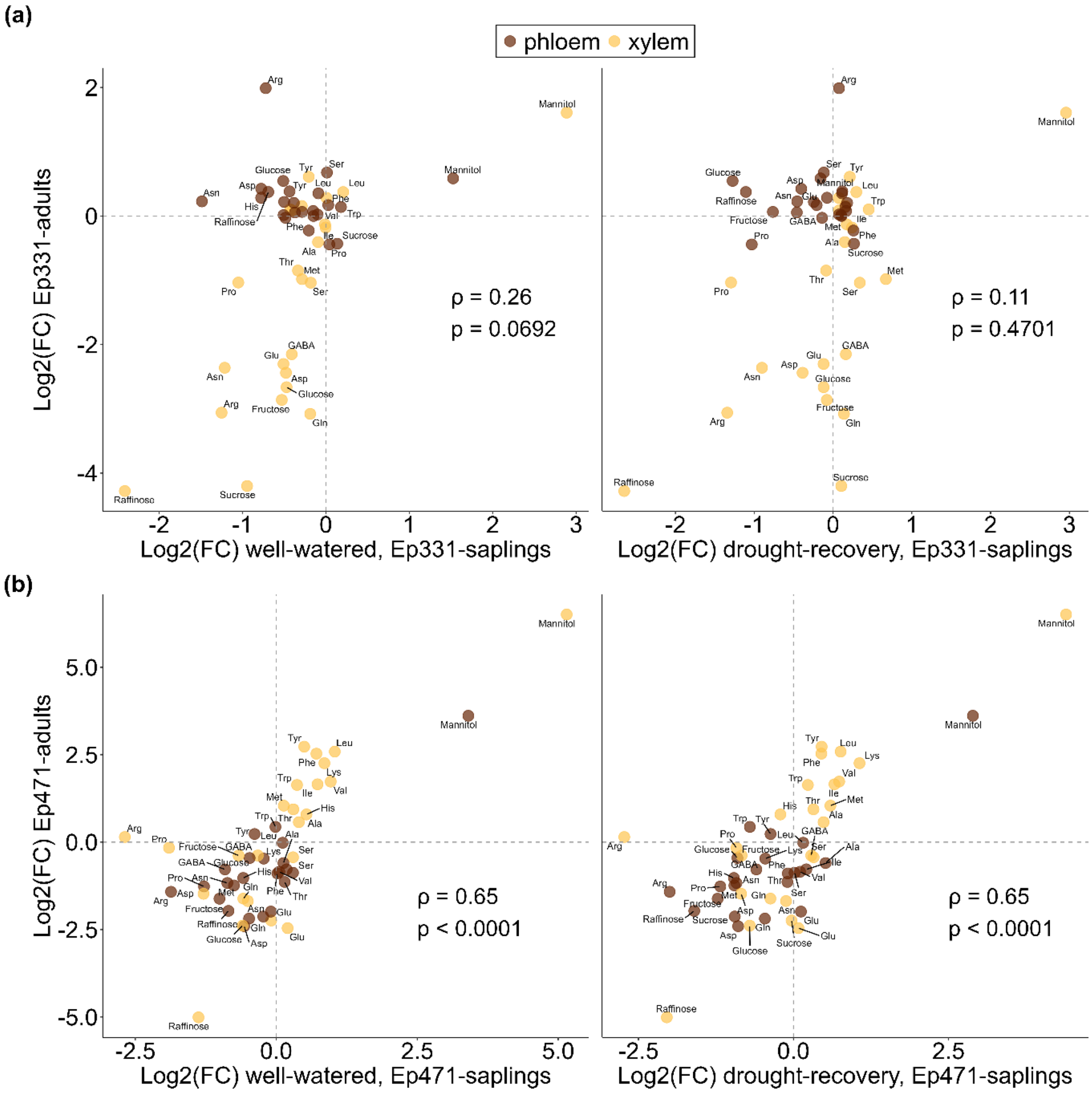


**Fig. S12**. Correlation of metabolite fold-changes between 4-year-old and ~60-year-old Norway spruce trees inoculated with two strains of *E. polonica* (Ep471 and Ep331). $Log_2$(fold-change) of saccharides and amino acids in saplings and adult trees were calculated relative to their respective mock inoculated control). (**a**) Plants infected with Ep331. (**b**) Plants infected with Ep471. Norway spruce saplings were subjected to two water regimes: well-watered (left panel) or drought until 28 dpi, after which well-watered conditions were restored (right panel). Points represent individual metabolites ($n = 48$). Spearman’s rank correlation ($\rho$) and the associated p-value are depicted on the plot.
